# Voltage-Sensor Trapping Underlies Slow Inactivation of Grasshopper Mouse Na_V_1.8 by Scorpion Venom Peptide NaTx36

**DOI:** 10.64898/2026.12.11.773287

**Authors:** Kiran George, Ashlee H. Rowe

## Abstract

Voltage-gated sodium channel (Na_V_) Na_V_1.8 contributes to the generation of action potentials in peripheral nociceptors that carry pain signals to the brain. Slow inactivation of Na_V_1.8 currents is a process that reduces available Na^+^ conductance over time scales of hundreds of milliseconds to seconds, contributing to the adaptation of action potential firing in nociceptive sensory neurons. Arizona (AZ) bark scorpion venom induces burning, stinging pain. However, southern grasshopper mice, scorpion predators, are resistant to painful stings. We previously isolated a peptide (NaTx36) from AZ bark scorpion venom and showed that it inhibits recombinant grasshopper mouse Na_V_1.8 (OtNa_V_1.8) expressed in ND7/23 cells. Here, we show that NaTx36 traps the OtNa_V_1.8 domain I (D_I_) voltage sensor to hyperpolarize channel activation followed by transition to the slow inactivated state. NaTx36-mediated slow inactivation is use and frequency dependent. Moreover, NaTx36 decreases the time course for OtNa_V_1.8 channels to enter slow inactivated states and delays recovery of channels from inactivation. While hyperpolarizing membrane potentials abolished the inhibitory effects of NaTx36, they did not block the voltage-sensor trapping effects on channel activation. Taken together, the data suggest that NaTx36 activates OtNav1.8 channels and then stabilizes the channels in a slow inactivated state. Na_V_1.8 is linked to neuropathic and inflammatory pain, highlighting the potential for Na_V_1.8 to serve as a drug target. Yet the biophysical mechanisms that link Na_V_1.8 activation and slow inactivation are not completely understood. Characterizing the mechanisms that regulate pain signal transmission, particularly mechanisms that inactivate signals, would advance the development of non-addictive therapeutics for pain relief. Interactions between NaTx36 and OtNav1.8 provide a powerful system for identifying how a peptide can regulate the transition of Na_V_1.8 from the activated to slow inactivated state. Peptides that stabilize Na_V_1.8 in the slow inactivated state could serve as templates for designing non-addictive pain therapeutics.

## INTRODUCTION

Voltage-gated sodium channels (Na_V_) are critical for initiating and propagating the action potentials (AP) that underlie neuronal signaling and muscle contraction [1–4]. The pore-forming alpha subunit is comprised of four repeating domains (D_I_ – D_IV_) (Fig. 1). Each domain has 6 membrane-spanning helices (S1-S6). The extracellular loop that extends into the membrane between S5 and S6 forms two pore loops (S5 – SS1, SS2 – S6). The four domains of the Na^+^ channel are organized such that the loops face each other and form an ion-permeating pore. The S4 segments of each domain contain positively charged amino acids which function as voltage sensors. Depolarization of the membrane imposes electrostatic forces on these positive charges, resulting in movement of the S4 segments and channel opening. The outward movements of the S4 segments in D_I_ – D_III_ initiate channel activation (opening); the S4 in the fourth domain detects channel opening and initiates fast inactivation [5–7]. During fast inactivation, part of the intracellular D_III_ – D_IV_ linker moves into the mouth of the channel, forming an inactivation particle that blocks the pore and prevents further influx of Na^+^ ions. While fast inactivation inhibits channels over milliseconds (ms), a second type of inactivation, slow inactivation, renders channels unavailable over longer timescales [8–11].

**Fig. 1.**
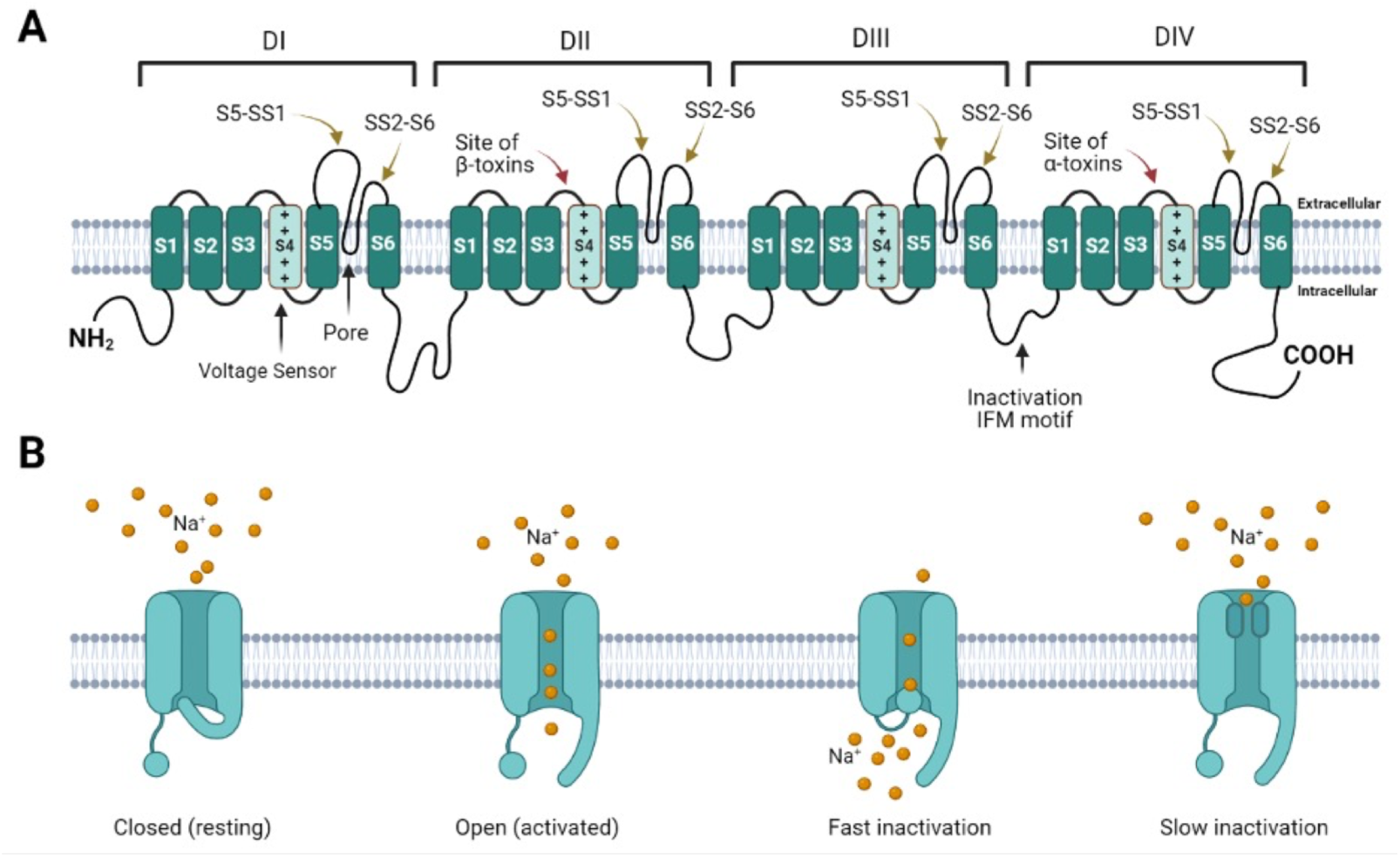
Schematic of typical voltage-gated sodium channel structure. **A** The NaV alpha subunit is comprised of four domains (DI – DIV) with six repeating transmembrane segments (S1 – S6). The loop between S5 and S6 extends into the pore forming two extracellular pore loops (S5 – SS1, SS2 – S6). The intracellular loop between D_III_ and D_IV_ forms the fast inactivation particle. Scorpion alpha (α) toxins bind the DIV S3 – S4 linker and beta (β) toxins bind the DII S3 – S4 linker. **B** Schematic of NaV channels embedded in the bilipid membrane layer. Physical states of NaV are shown corresponding to movement of sodium (Na+) ions. (Fig. modified from George et al., 2022).

Primary sensory nociceptive neurons, whose cell bodies reside in the dorsal root ganglia (DRG) of the body and limbs, or trigeminal ganglia (TG) of the head, detect noxious stimuli and transmit pain signals to the central nervous system (CNS) [12–15]. In small-diameter nociceptive neurons, sodium channels Na_V_1.7, Na_V_1.8, and Na_V_1.9 differentially contribute to the membrane excitability underlying the action potentials that transmit pain signals to the brain [12–18]. Na_V_1.8 is a key regulator of pain signaling because it generates large tetrodotoxin-resistant (TTX-R) sodium currents that form the rising phase of action potentials [17, 19–21]. In addition, Na_V_1.8 exhibits unique time and voltage-dependent properties that shape the excitability of nociceptive neurons [22, 23]. For example, Na_V_1.8 currents are characterized by depolarized voltage-dependence of activation and fast inactivation, slow inactivation kinetics, and persistent currents [18, 24, 25]. The critical contribution of Na_V_1.8 to sensory neuron excitability and pain is highlighted by numerous studies linking Na_V_1.8 activity to nerve damage, inflammatory, cold, and mechanical pain models [20, 21, 23, 26–38]. Moreover, mutations identified in the gene encoding Na_V_1.8 (scn10a) have been linked to humans suffering from genetic pain disorders [33, 34].

Blair and Bean showed that repetitive stimulation of small-diameter rat DRG neurons with current injections or capsaicin produced fast adaptation of AP firing [39]. Adaptation of AP firing was attributed to a cumulative reduction in available TTX-R Na^+^ conductance. Voltage clamp experiments revealed that TTX-R currents were use dependent at low frequencies (1 Hz). Given that channels recovered from fast inactivation within 10 – 30 ms, the use-dependent reduction in TTX-R current was attributed to slow inactivation. Slow inactivation is a process that reduces available Na^+^ conductance over time scales of hundreds of milliseconds to seconds (s) [8–11]. TTX-R channels easily enter slow inactivated states in response to moderate depolarizations. For example, Blair and Bean showed that slow inactivation of TTX-R channels was approximately 95% complete after a 5 s depolarization to −20 mV [39].

Arizona (AZ) bark scorpions (*Centruroides sculpturatus*) produce painful venom [40–43]. Pain signals are initiated by venom peptide toxins that activate Na_V_1.7. Yet, southern grasshopper mice (*Onychomys torridus*) prey on bark scorpions because they are resistant to the pain-inducing peptides in the venom [44, 45]. When grasshopper mice are stung, venom peptides bind and inhibit Na_V_1.8, blocking the action potentials that carry pain signals to the brain [46]. Pre-injecting grasshopper mice with venom reduces their paw licking response to formalin, a chemical that causes inflammatory pain [46]. We identified a peptide (NaTx36) from AZ bark scorpion venom and showed that NaTx36 inhibits a recombinant grasshopper mouse Na_V_1.8 channel (OtNa_V_1.8, expressed in ND7/23 cells) in a concentration dependent manner [47, 48]. Electrophysiological analyses showed that NaTx36 hyperpolarizes the voltage dependence of OtNa_V_1.8 activation, steady state inactivation, and slow inactivation. Site-directed mutagenesis and computational structural modeling showed that NaTx36 has three binding sites on OtNa_V_1.8 comprised of the domain I voltage sensing module (VSD_I_) S1 – S2 and S3 – S4 extracellular linkers, and the pore domain II (PD_II_) S5 – SS1 linker.

Taken together, the data suggest a novel mechanism where NaTx36 targets the VSD_I_ and PD_II_ to activate OtNa_V_1.8 and then enhance channel transition to an inactivated state. To characterize the mechanism underlying NaTx36 inhibition of OtNa_V_1.8, we measured the biophysical effects of NaTx36 on OtNa_V_1.8 gating. Here, we show that NaTx36 uses a voltage-sensor trapping mechanism to inactivate OtNa_V_1.8 in a use-dependent manner. NaTx36 reduces the time course for OtNa_V_1.8 channels to enter slow inactivated states and delays the recovery of available channels. Hyperpolarizing membrane potentials decrease the inhibitory effects of NaTx36, but they do not abolish the hyperpolarizing effects of NaTx36 on the voltage-dependence of activation. The biophysical mechanisms that regulate Na_V_1.8 gating are not completely understood, particularly the mechanisms that regulate transition from the activated state to a slow inactivated state [23]. Interaction between NaTx36 and OtNav1.8 provides the opportunity to examine the biophysical mechanisms underlying the transition from activated to slow inactivated states. A better understanding of these biophysical mechanisms would advance efforts to design effective, non-addictive pain therapeutics that inactivate human Na_V_1.8.

## RESULTS

### NaTx36 shifts the voltage dependence of OtNa_V_1.8 activation to hyperpolarized membrane potentials

Our previous work showed that NaTx36 inhibited TTX-R Na^+^ current recorded from recombinant OtNa_V_1.8 channels with a half-maximal inhibitory concentration (IC_50_) of 0.68 µM [48]. To characterize the effects of NaTx36 on activation, we expressed OtNa_V_1.8 in ND7/23 cells and recorded the effects of 1.39 µM NaTx36 on channels at membrane potentials ranging from −80 to +40 mV (50 ms pulses). We used 1.39 µM NaTx36 because in our previous study this concentration produced a three-fold reduction in OtNa_V_1.8 Na^+^ current density. NaTx36 inhibited TTX-R peak Na^+^ current density and shifted the voltage dependence of activation to hyperpolarized membrane potentials (Fig. 2A and B). The current-voltage relationship shows that channels begin to open around −45 mV in the presence of NaTx36 compared to untreated channels that begin to open around −25 mV. Conductance (G/Gmax) curves show that NaTx36 shifted the half-maximal activation (V_1/2_) to hyperpolarized membrane potentials. The difference between the mean V_1/2_ for control and NaTx36 treated channels was −11.88 ± 0.35 mV (*p* < 0.0001) (Fig. 2C and D). Scorpion peptide toxins that modify Na_V_ gating are typically categorized as alpha (α) or beta (β) depending on the channel binding site and effect on gating [49–51]. β peptide toxins bind the D_II_ S3 – S4 linker (Fig. 1A) and hyperpolarize the voltage-dependence of Na_V_ activation, making channels likely to open closer to resting membrane potential [52]. The data showing that NaTx36 hyperpolarizes the voltage dependence of activation for OtNa_V_1.8 channels suggest that NaTx36 functions as a β toxin.

**Fig. 2.**
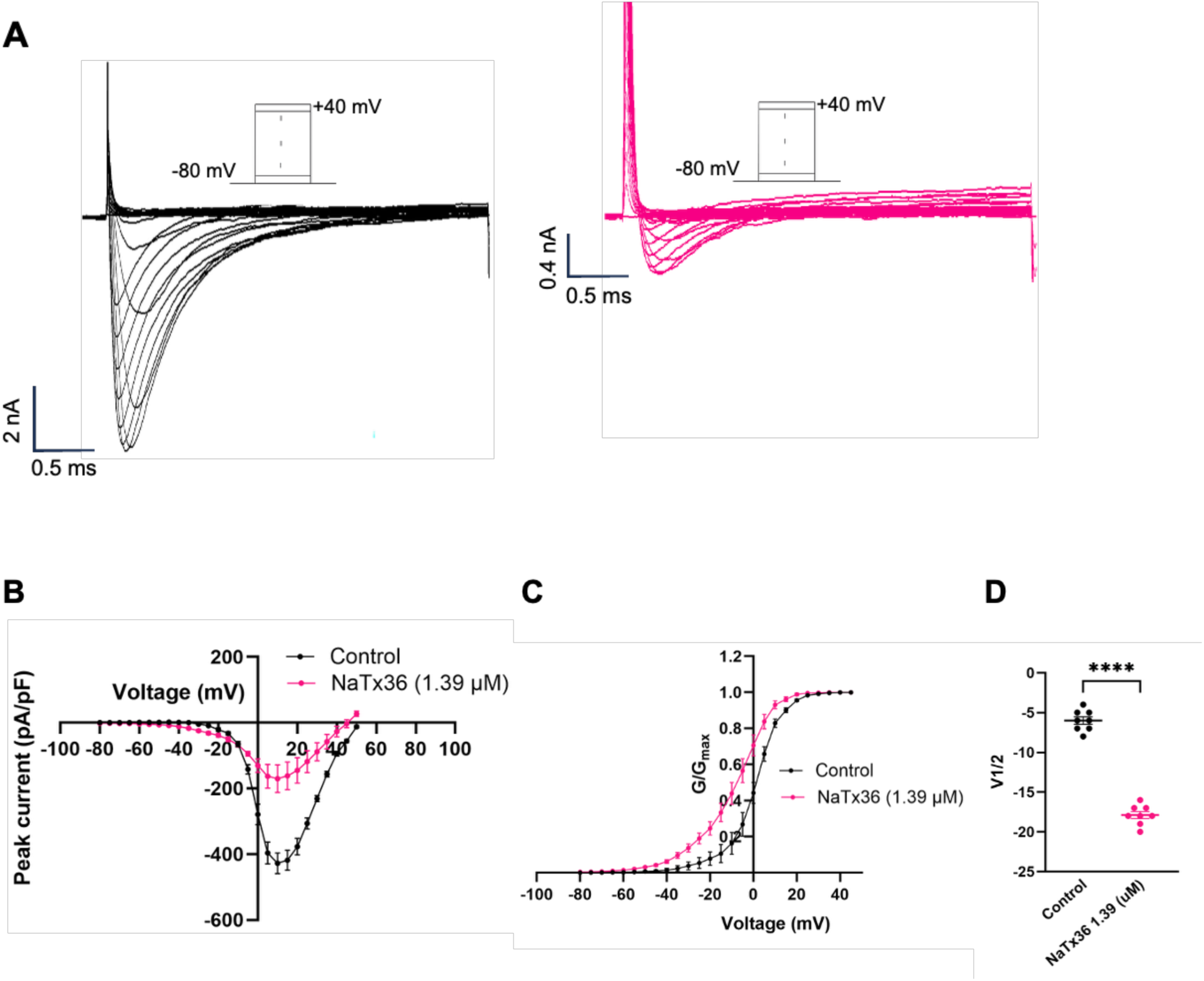
Effects of NaTx36 on OtNaV1.8 activation. **A** Representative whole-cell OtNaV1.8 Na+ current traces before (black) and after (pink) the application of NaTx36 (1.39 μM) show that NaTx36 inhibits Na+ current. TTXR Na^+^ current was recorded from OtNaV1.8 expressed in ND7/23 cells using the voltage-clamp mode. The pulse protocol is shown as inset. **B** The current-voltage relationship (I-V) of OtNaV1.8 Na+ current density before (black) and after (pink) application of 1.39 μM NaTx36. **C** Normalized conductance (G/Gmax) values were plotted against the voltage pulses and fit with a Boltzmann function. **B-C** Data points shown as mean ± SEM. **D** NaTx36 significantly shifts the half-maximal activation (V_1/2_) to hyperpolarized membrane potentials (V_1/2_ mean difference between control and NaTx36 = −11.88 mV ± 0.35 SEM, *N* = 8 cells). Paired t-test (t = 33.89, df = 7, **** *p* < 0.0001). Each data point represents the V_1/2_ for each cell with the mean and SEM plotted.

### NaTx36 uses a voltage-sensor trapping mechanism to hyperpolarize OtNa_V_1.8 activation

Scorpion venom β-peptide toxins shift the voltage dependence of activation through a mechanism called “voltage-sensor trapping” [49, 52]. The mechanism proposes that β-peptides bind Na_V_ at the D_II_ S3 – S4 linker, trapping the S4 voltage sensor in the outward, activated conformation. By trapping the D_II_ voltage sensor, β-peptides make the channel more likely to open near resting membrane potentials [49, 52]. We used the voltage-sensor trapping protocol to determine whether NaTx36 traps a voltage sensor to shift the voltage dependence of OtNa_V_1.8 channel activation toward hyperpolarized membrane potentials (Fig. 3A). Recombinant OtNa_V_1.8 channels were expressed in ND7/23 cells. The membrane potential for untreated channels was held at −80 mV followed by a 100 ms depolarizing pulse to +20 mV. The membrane potential was returned to −80 mV for 100 ms to allow recovery from fast inactivation and then a brief conditioning pulse to +60 mV was applied to drive all the voltage sensors to the outward, activated position. The membrane potential was returned to −80 mV to remove fast inactivation and a test pulse to −40 mV was applied. Channels were then incubated in NaTx36 and the protocol was repeated. Peak Na^+^ current was recorded at test pulses +20 mV and −40 mV before and after incubation with NaTx36. We used a two-way repeated measures ANOVA to evaluate whether the inhibitory effects of NaTx36 on OtNa_V_1.8 peak Na^+^ current varied in response to different membrane test potentials. As expected, control channels produced more Na^+^ current than NaTx36 inhibited channels in response to a +20-mV depolarizing test pulse. Peak Na^+^ current density recorded from control channels was 636.70 pA/pF while current density for NaTx36 treated channels was 136.70 pA/pF (mean difference = 500.00 pA/pF, SE of difference = ±25.03, *N* = 6 cells) (Fig. 3B and C). Na_V_ typically produce low levels of Na^+^ current at membrane potentials of −40 mV. However, if a strong conditioning pulse to +60 mV drives voltage sensors to the activated position, enabling NaTx36 to trap voltage sensors and hyperpolarize the voltage dependence of activation, then we expected NaTx36 treated channels to produce more Na^+^ current in response to a −40 mV test pulse than untreated channels. As expected, peak Na^+^ current at −40 mV was substantially lower under control conditions compared to NaTx36 treatment. Peak Na^+^ current density recorded from control channels was 23.33 pA/pF while NaTx36 treated channels was 228.30 pA/pF (mean difference = −205.00 pA/pF, SE of difference = ±11.97, *N* = 6 cells) (Fig. 3B and C). The ANOVA revealed a significant interaction between NaTx36 and membrane test potentials, *F*(1.35, 6.72) = 252.20, *p* < 0.0001 (Geiser-Greenhouse correction 0.4482). Tukey’s multiple comparisons test confirmed that control channels produced Na^+^ current in response to depolarizing membrane potentials at +20 mV compared to hyperpolarizing potentials at −40 mV (*p* < 0.0001). Post hoc tests also confirmed that NaTx36 significantly inhibited peak Na^+^ current at +20 mV compared to control channels (*p* < 0.0001), while at −40 mV, where Na_V_ typically produce low levels of Na^+^ current, NaTx36 treated channels produced significantly more current than control channels (*p* < 0.0001). Post hoc tests confirmed that NaTx36 treated channels produced significantly more Na^+^ current at −40 mV than +20 mV (*p* = 0.0095). These data suggest that fewer NaTx36 treated OtNa_V_1.8 channels have transitioned to an inactivated state at −40 mV compared to +20 mV. Taken together, these data suggest that NaTx36 functions as a β-peptide, trapping a voltage sensor to shift the voltage dependence of activation and produce Na^+^ current at hyperpolarized membrane potentials.

**Fig. 3.**
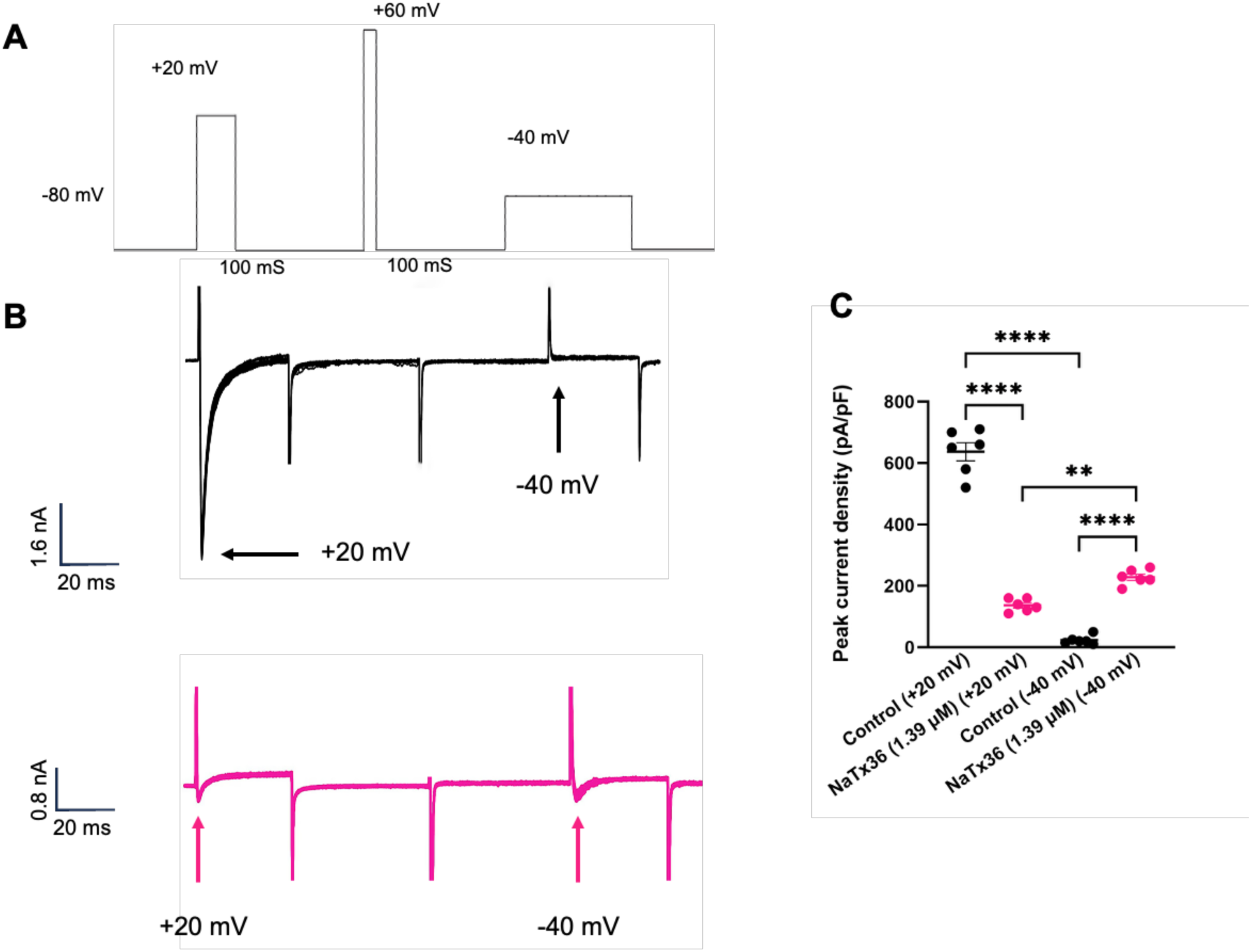
NaTx36 voltage-sensor trapping mechanism. **A** Voltage sensor trapping protocol. A test pulse to +20 mV was applied from a holding potential of −80 mV, followed by a 100 ms holding potential of −80 mV. Next, a 1 ms conditioning pulse was applied to +60 mV. The cells were again held at −80 mV for 100 ms and a 50 ms test pulse was applied to −40 mV. This protocol was repeated for 20 pulses every 5 seconds. TTXR Na^+^ current was recorded from OtNa_V_1.8 expressed in ND7/23 cells. **B** Current traces recorded in response to test pulses at +20 mV and −40 mV before (black) and after the application of NaTx36 (1.39 µM, pink). **C** At +20 mV, the peak Na^+^ current density recorded from control channels (black) was greater than NaTx36 treated channels (1.39 µM, pink) (control = 636.70 pA/pF, NaTx36 treated channels = 136.70 pA/pF, mean difference = 500.00 pA/pF, SE of difference = ±25.03, *N* = 6 cells. At −40 mV, control channels produced less current than NaTx36 treated channels (1.39 µM, pink) (control = 23.33 pA/pF, NaTx36 treated channels = 228.30 pA/pF, mean difference = −205 pA/pF, SE of difference = ±11.97, *N* = 6 cells). A repeated measures two-way ANOVA revealed a significant interaction effect between NaTx36 and membrane test potentials, *F*(1.35, 6.72) = 252.20, *p* < 0.0001 (Geiser-Greenhouse correction 0.4482). Post hoc tests used Tukey’s multiple comparisons (\*\*\*\**p* < 0.0001, \*\**p* = 0.0095). Each data point represents the peak Na^+^ current density (pA/pF) for each cell with the mean and SEM plotted.

### OtNa_V_1.8 D_I_ S4 voltage sensor is target of NaTx36 voltage-sensor trapping

We showed that NaTx36 functions as a β-peptide toxin that uses the voltage-sensor trapping mechanism to shift the voltage-dependence of OtNa_V_1.8 activation to hyperpolarized membrane potentials (Fig. 3). Numerous reports on scorpion β-peptides have shown that the peptides bind the Na_V_ D_II_ S3 – S4 linker to trap the D_II_ S4 voltage sensor in the outward conformation [49, 52–54]. We previously showed that both AZ bark scorpion venom and NaTx36 lose the capacity to inhibit OtNa_V_1.8 when the D_I_ S4 outermost gating charge arginine (R^241^) was substituted with glycine (G) [48]. In contrast, both venom and NaTx36 could still inhibit OtNa_V_1.8 Na^+^ current when the D_II_ S4 outermost gating charge was substituted with glycine [48]. Computational structural modeling revealed that a glutamine (Q^41^) in the NaTx36 peptide forms a salt bridge with arginine (R^241^), the outermost gating charge in the OtNa_V_1.8 VSD_I_ S4. These results suggest that NaTx36 traps the D_I_ but not the D_II_ S4 voltage sensor. To determine whether NaTx36 traps either of the OtNa_V_1.8 D_III_ or D_IV_ voltage sensors, we substituted lysine K^1249^ with glycine G, and arginine R^1575^ with glycine G in the outermost gating charge positions of the D_III_ and D_IV_ S4 voltage sensors, respectively, and recorded the effects of NaTx36 on TTX-R Na^+^ current. Untreated D_III_ mutant channels (control) produced TTX-R Na^+^ current, which shows that the voltage sensor mutation did not disrupt channel function. However, NaTx36 significantly inhibited peak TTX-R Na^+^ current recorded from channels with mutated D_III_ S4 voltage sensors. The mean peak Na^+^ current density recorded from NaTx36 treated D_III_ mutant channels was 159.70 pA/pF while the current density recorded from control channels was 709.80 pA/pF (difference = −550.20 pA/pF, SE of difference = ±23.10, *N* = 6 cells) (Fig. 4A – 4B). We observed similar results for the mutant D_IV_ S4 channels compared to control channels. The mean peak Na^+^ current density recorded from NaTx36 treated D_IV_ mutant channels was 198.00 pA/pF, and the current recorded from control channels was 754.20 pA/pF (difference = −556.20 pA/pF, SE of difference = ±25.88, *N* = 6 cells) (Fig. 4C – 4D).

**Fig. 4.**
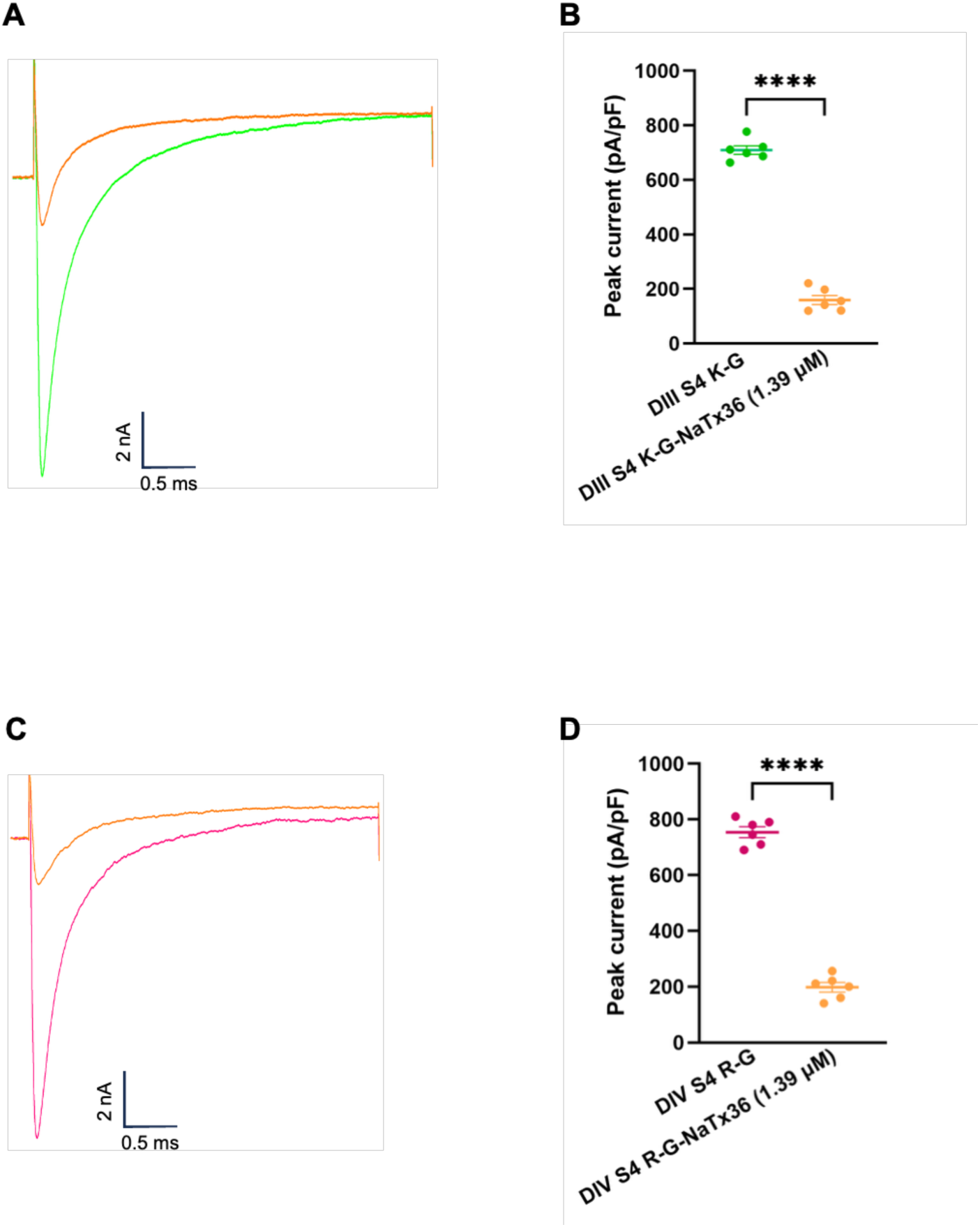
Effects of NaTx36 on OtNa_V_1.8 D_III_ and D_IV_ S4 voltage sensors. OtNa_V_1.8 channels were expressed in ND7/23 cells. TTX-R Na^+^ currents were elicited using a depolarizing pulse to +20 mV for 50 ms from a holding potential of −80 mV. **A** Whole cell current traces recorded from OtNa_V_1.8 channels where the D_III_ S4 outer most gating charge lysine was substituted with glycine (D_III_ S4 K-G) in the absence (control, green) and presence of NaTx36 (1.39 µM, gold). **B** NaTx36 significantly inhibited peak currents recorded from mutant channels (mean peak Na^+^ current density: NaTx36 treated D_III_ mutant channels = 159.70 pA/pF, control = 709.80 pA/pF, difference = −550.20 pA/pF, SE of difference = ±23.10, *N* = 6 cells). Unpaired t-test with Welch’s correction (t = 23.82, df = 9.94, **** *p* < 0.0001). **C** Whole cell current traces recorded from OtNa_V_1.8 channels where the D_IV_ S4 outer most gating charge arginine was substituted with glycine (D_IV_ S4 R-G) in the absence (control, pink) and presence of NaTx36 (1.39 µM, gold). **D** NaTx36 significantly inhibited peak currents recorded from mutant channels (mean peak Na^+^ current density: NaTx36 treated D_IV_ mutant channels = 198.00 pA/pF, control = 754.20 pA/pF, difference = −556.20 pA/pF, SE of difference = ±25.88, *N* = 6 cells). Unpaired t-test with Welch’s correction (t = 21.49, df = 9.87, **** *p* < 0.0001). **B** and **D**, each data point represents the peak Na^+^ current for each cell with the mean and SEM plotted.

These results support our hypothesis that NaTx36 exclusively targets the OtNa_V_1.8 D_I_ S4 voltage sensor.

### Hyperpolarized membrane holding potentials reduce the inhibitory effects of NaTx36

Membrane depolarization causes Na_V_ to open briefly, allowing an influx of Na^+^ ions to further depolarize membranes and generate action potentials [1–4]. The outward movements of the D_I_ – D_III_ voltage sensors initiate channel activation while the D_IV_ voltage sensor detects channel opening and initiates fast inactivation [55]. During fast inactivation, amino acids in the D_III_ – D_IV_ intracellular linker form a particle that occludes the channel pore, preventing the flux of Na^+^ ions. Fast inactivation occurs on timescales of milliseconds and is removed when the membrane repolarizes. A second type of inactivation, slow inactivation, occurs when the pore loops change conformation to block the flux of Na^+^ ions [8–10, 56]. Slow inactivation occurs on time scales of seconds to minutes and is removed by strong, hyperpolarizing membrane potentials. Our previous work showed that NaTx36 hyperpolarizes OtNa_V_1.8 steady-state fast and slow inactivation [48]. We also showed that while NaTx36 inhibited OtNa_V_1.8 Na^+^ current when membrane holding potentials were −80 mV, the inhibitory effects of NaTx36 on OtNa_V_1.8 channels were reduced when the membrane holding potentials were hyperpolarized to −120 mV [48]. While fast inactivation is removed by holding potentials of −80 mV, slow inactivation is removed by holding channels at strong hyperpolarizing membrane potentials. To further explore the effects of hyperpolarizing membrane potentials on NaTx36 inhibitory effects, we expressed OtNa_V_1.8 in ND7/23 cells and measured the peak TTX-R Na^+^ current at four different holding potentials before and after NaTx36 (Fig. 5). Compared to control conditions, hyperpolarized membrane holding potentials relieved the inhibitory effects of NaTx36. At −140 mV, mean peak Na^+^ current density for control channels was 506.30 pA/pF and current density for NaTx36 treated channels was 500.00 pA/pF (difference = 6.33 pA/pF, SE of difference = ±1.20, *N* = 6). At −120 mV, mean peak Na^+^ current density for control channels was 451.70 pA/pF and NaTx36 treated channels was 430.80 pA/pF (difference = 20.83 pA/pF, SE of difference = ±4.17, *N* = 6). However, when membrane holding potentials were shifted to more positive values, NaTx36 significantly inhibited OtNa_V_1.8 peak Na^+^ current. At −100 mV, mean peak current density for control channels was 541.70 pA/pF while current density for NaTx36 treated channels was 365.00 pA/pF (difference = 176.70 pA/pF, SE of difference = ±15.63, *N* = 6). At −80 mV, peak current for control channels was 568.30 pA/pF and NaTx36 treated channels was 141.70 pA/pF (difference = 426.70 pA/pF, SE of difference = ±36.39, *N* = 6) (Fig. 5A – C). A repeated measures ANOVA revealed a significant interaction between NaTx36 and membrane holding potentials, *F*(2.63, 13.16) = 32.84, *p* < 0.0001 (Geiser-Greenhouse correction 0.376). Šídák’s multiple comparisons test confirmed that the inhibitory effects of NaTx36 were reduced by hyperpolarized holding potentials (−140 mV adjusted *p* = 0.013, 95% CI [1.78, 10.89]; −120 mV adjusted *p* = 0.0163, 95% CI [5.04, 36.63]; −100 mV adjusted *p* = 0.0004, 95% CI [117.40, 235.90]; −80 mV adjusted *p* = 00003, 95% CI [288.70, 564.60]). These data suggest that NaTx36 inhibits Na^+^ current by stabilizing OtNa_V_1.8 channels in a slow inactivated state where channels are unavailable.

**Fig. 5.**
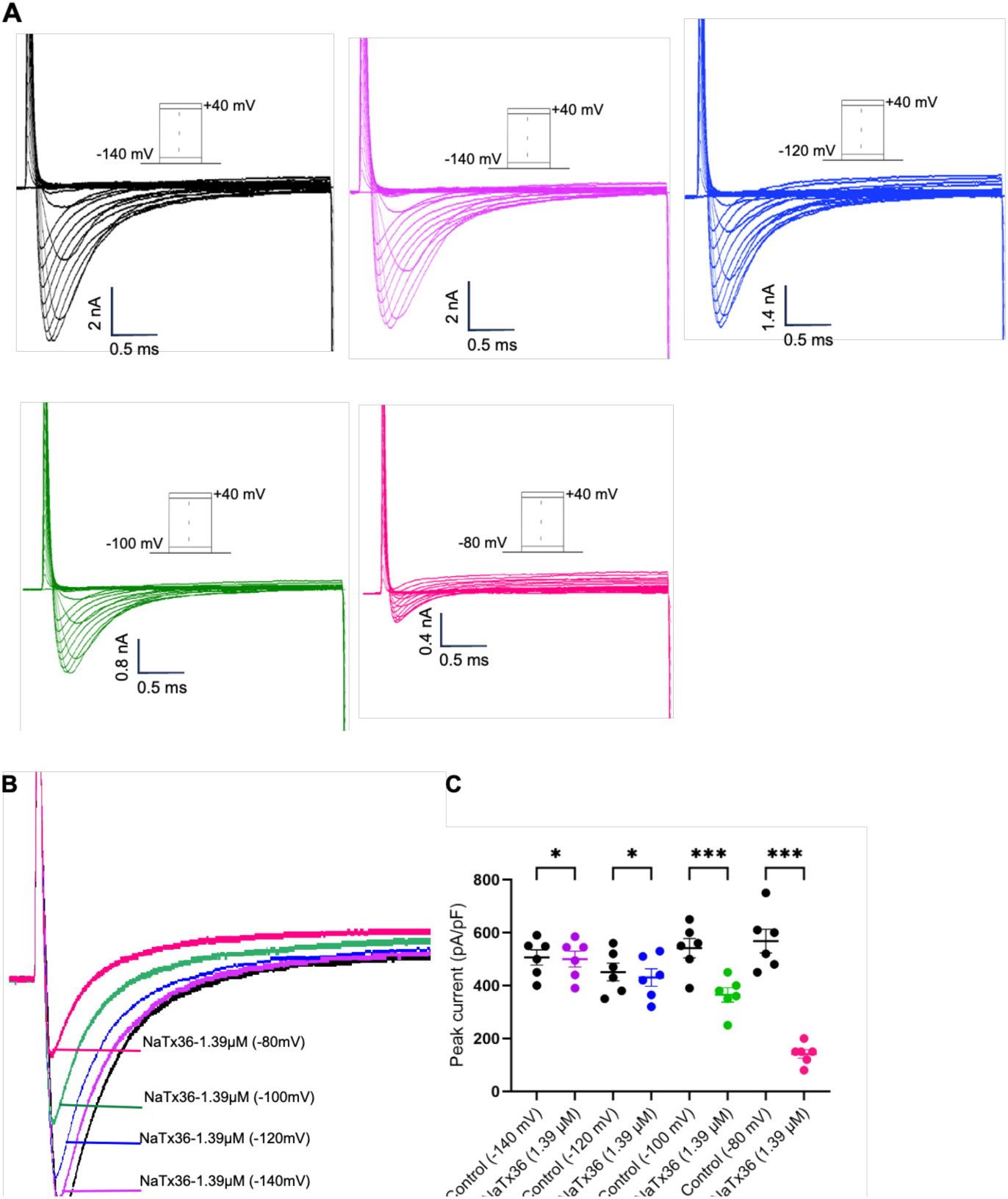
Effects of holding potential on NaTx36 inhibition of OtNa_V_1.8. **A** Representative TTX-R Na^+^ current traces recorded from control (black) and NaTx36 (1.39 µM) treated channels at different membrane holding potentials: −140 (purple), −120 mV (blue), −100 mV (green), and −80 mV (pink). Insets show the experimental protocols. Currents were elicited by a series of depolarizing pulses from negative holding potentials to +40 mV in 10 mV increments for 50 ms. **B** The traces represent the Na^+^ currents evoked at 0 mV from different holding potentials (−140 mV, −120, −100, −80 mV) before and after NaTx36 application. **C** Peak Na^+^ current density at different holding potential shows no difference between control and NaTX36 (1.39 µM) treated cells held at −140 mV and −120 mV. In contrast, cells held at −100 mV and −80 mV show significant reduction in peak current amplitude. A repeated measures ANOVA revealed a significant interaction between NaTx36 and membrane holding potentials, *F*(2.63, 13.16) = 32.84, *p* < 0.0001 (Geiser-Greenhouse correction 0.376). Šídák’s multiple comparisons test confirmed that the inhibitory effects of NaTx36 were reduced by hyperpolarized holding potentials (−140 mV adjusted \**p* = 0.013, 95% CI [1.78, 10.89]; −120 mV adjusted \**p* = 0.0163, 95% CI [5.04, 36.63]; −100 mV adjusted \*\*\**p* = 0.0004, 95% CI [117.40, 235.90]; −80 mV adjusted \*\*\**p* = 00003, 95% CI [288.70, 564.60], error bars represent mean ± SEM, ND7/23 cells *N* = 6 tested at each holding potential).

### Hyperpolarizing potentials do not alter NaTx36 voltage-sensor trapping effects

We showed that hyperpolarizing membrane holding potentials relieve the inhibitory effects of NaTx36 (Fig. 5). To determine whether hyperpolarizing holding potentials also relieve NaTx36 voltage-sensor trapping effects, we constructed IV curves for Na^+^ current recorded from OtNa_V_1.8 before and after application of NaTx36 at hyperpolarizing membrane holding potentials (Fig. 6). As expected, the inhibitory effects of NaTx36 were relieved when the channels were held at hyperpolarizing membrane potentials of –120 mV (Fig. 6A). However, while hyperpolarizing holding potentials decreased the capacity of NaTx36 to inhibit peak Na^+^ current, the peptide maintained the capacity to left-shift the voltage-dependence of activation (Fig. 6B). NaTx36 opened channels at negative potentials where they would not typically open and left-shifted channel conductance (Fig. 6C). The V_1/2_ for NaTx36 treated channels was hyperpolarized compared to the untreated channels (mean of differences = –10.29 ± 2.146, ND7/23 cells, *N* = 7, paired t-test: t = 4.793, df = 6, *p* = 0.003) (Fig. 6D). The left shift in the voltage-dependence of activation and conductance suggests that hyperpolarizing membrane potentials do not cause NaTx36 to dissociate from the channel. NaTx36 maintains the capacity to trap the OtNa_V_1.8 D_I_ voltage sensor and open channels at membrane potentials close to –55 mV.

**Fig. 6.**
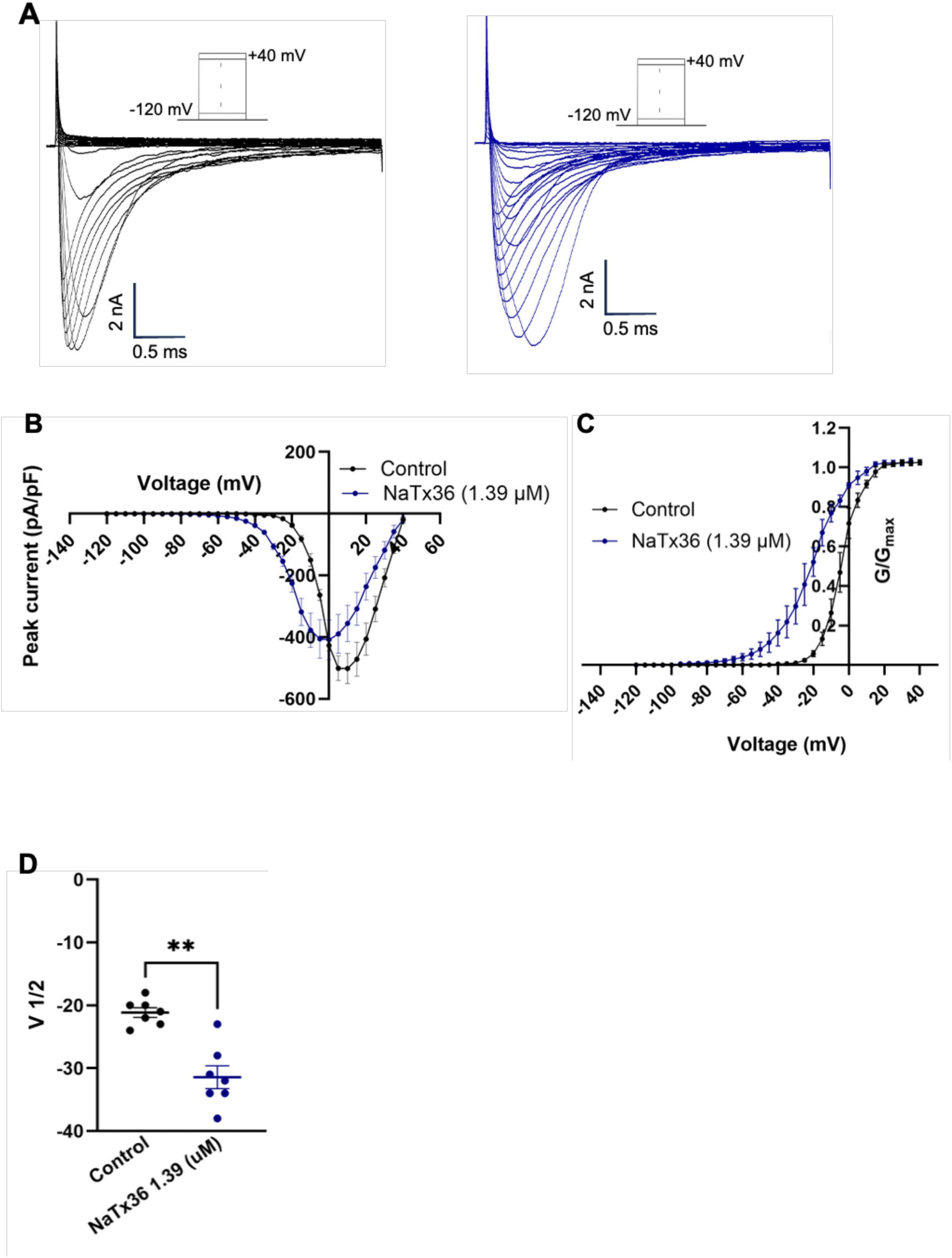
Effects of hyperpolarizing membrane holding potentials on NaTx36 voltage sensor trapping. **A** Representative TTX-R Na^+^ current traces recorded before and after application of NaTx36 (1.39 µM), using a hyperpolarized membrane holding potential (−120 mV). Insets show the experimental protocols. The currents were elicited by a series of depolarizing step pulses from –120mV to +40 mV in 10 mV increments for 50 ms. **B** The current-voltage relationship (I-V) and **C** conductance (G/G_max_) for OtNa_V_1.8 Na^+^ current in the absence (black) and presence of NaTx36 (1.39 µM, blue) using a membrane holding potential of –120 mV. **D** NaTx36 significantly shifted the V_1/2_ to hyperpolarized membrane potentials (mean of differences = −10.29 ± 2.15, ND7/23 cells, *N* = 7). Paired t-test: t = 4.793, df = 6, \*\**p* = 0.003. Data points are shown as mean ± SEM.

### NaTx36 inhibitory effects on OtNa_V_1.8 are use dependent

Repeated stimulation of rat Na_V_1.8 causes a use-dependent reduction in TTX-R Na^+^ current as channels enter slow inactivated states [39]. To determine if the inhibitory effects of NaTx36 are use dependent, we expressed recombinant OtNa_V_1.8 channels in ND7/23 cells and depolarized the membranes from –80 mV to +20 mV for 5 s. We measured peak Na^+^ current density across 30 pulses before and after application of NaTx36 (Fig. 7A). Across pulses 1 to 30, NaTx36 decreased the mean peak current density to –312.7 pA/pF compared to –480.1 pA/pF recorded under control conditions (difference = 167.4 pA/pF, SE of difference = ±6.79, *N* = 7 cells). A repeated measures two-way ANOVA confirmed an interaction between NaTx36 and pulse number, *F*(29, 180) = 20.55, *p* < 0.0001. Multiple comparisons using Šidák’s revealed that NaTx36 significantly inhibited peak current density from pulse 14 to pulse 30 (Table 1, Fig. 7B). The decrease in OtNa_V_1.8 Na^+^ current likely results from channels progressively entering slow inactivated states with each cumulative pulse.

**Table 1.** Šidák’s multiple comparisons test: use-dependent reduction in Na^+^ current.

| **Pulse Number** | **Peak Na<sup>+</sup> Current Mean Difference (pA/pF)** | **95% Confidence Intervals** | **Summary** | **Adjusted *p* Value** |
|---|---|---|---|---|
| 14 | 138.9 | 20.39 to 257.3 | ** | 0.0076 |
| 15 | 145.9 | 27.46 to 264.4 | ** | 0.0037 |
| 16 | 174.3 | 55.83 to 292.8 | *** | 0.0002 |
| 17 | 206.3 | 87.85 to 324.8 | **** | <0.0001 |
| 18 | 226.5 | 108.0 to 345.0 | **** | <0.0001 |
| 19 | 260.2 | 141.7 to 378.7 | **** | <0.0001 |
| 20 | 300.7 | 182.2 to 419.1 | **** | <0.0001 |
| 21 | 304 | 185.5 to 422.5 | **** | <0.0001 |
| 22 | 335.3 | 216.9 to 453.8 | **** | <0.0001 |
| 23 | 349.5 | 231.1 to 468.0 | **** | <0.0001 |
| 24 | 377 | 258.5 to 495.5 | **** | <0.0001 |
| 25 | 384 | 265.6 to 502.5 | **** | <0.0001 |
| 26 | 384.7 | 266.2 to 503.1 | **** | <0.0001 |
| 27 | 382.8 | 264.4 to 501.3 | **** | <0.0001 |
| 28 | 367.8 | 249.3 to 486.3 | **** | <0.0001 |
| 29 | 358.5 | 240.1 to 477.0 | **** | <0.0001 |
| 30 | 365.4 | 247.0 to 483.9 | **** | <0.0001 |

**Fig. 7.**
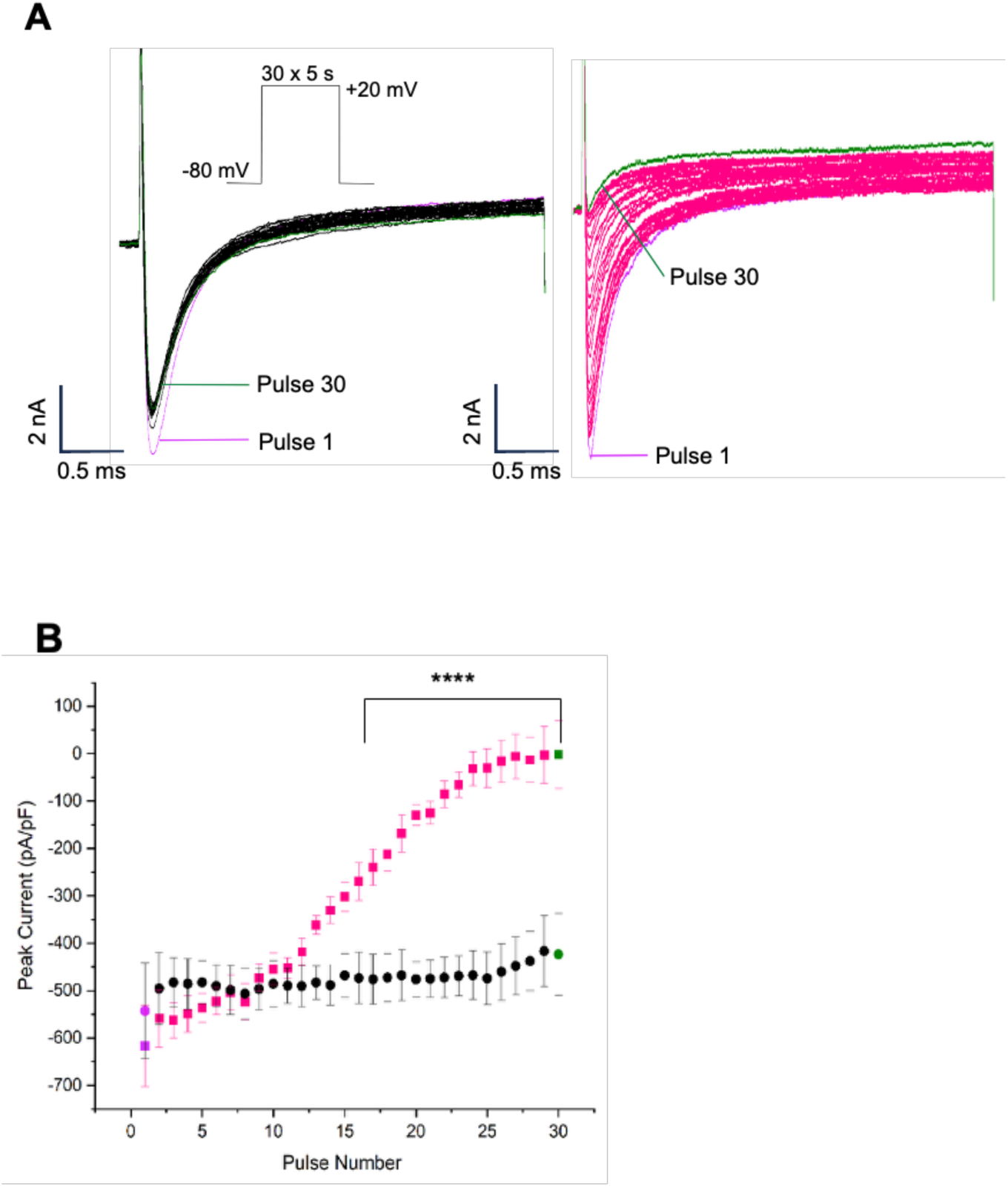
Use dependent effects of NaTx36 on OtNa_V_1.8 channels. **A** TTX-R Na^+^ current traces recorded from OtNa_V_1.8 expressed in ND7/23 cells are illustrated by pulses 1 to 30 in control and NaTx36 (1.39 µM) treated channels. Use dependent pulse protocol is shown as inset. The cells were held at –80 mV and then stepped to +20 mV (20 Hz) for 30 pulses (pulse duration = 5 seconds). Pulse 1 (purple), pulses 2 – 29 (control = black, NaTx36 = pink), and pulse 30 (green). **B** The average peak Na^+^ current density was plotted as a function of pulse number [pulse 1 purple, pulses 2 – 29 (control = black, NaTx36 = pink), and pulse 30 green, *N* = 7 cells]. NaTx36 decreased the mean peak Na^+^ current density across pulses 1 to 30 compared to control (mean NaTx36 = –312.7 pA/pF, mean control = –480.1 pA/pF, difference = 167.4 pA/pF, SE of difference = ±6.79, *N* = 7 cells). A repeated measures two-way ANOVA showed a significant interaction between NaTx36 and pulse number, *F*(29, 180) = 20.55, *p* < 0.0001. Šidák’s multiple comparisons test confirmed that NaTx36 decreased Na^+^ current from pulse 14 to 30 (\*\*\*\**p* < 0.0001). Data points show as mean ± SEM.

### Inhibitory effects of NaTx36 on OtNa_V_1.8 are frequency dependent

To determine the effects of stimulus frequency on NaTx36, cells were held at –80 mV and a train of 50, 8 ms depolarizing pulses to +20 mV was applied at three different frequencies (0.5, 1.0, and 5.0 Hz) before and after treatment with NaTx36 (Fig. 8A). NaTx36 decreased normalized Na^+^ current as a function of increasing pulse number and frequency, exerting the strongest inhibitory effects at 5 Hz (pulse 50) compared to control channels (Fig. 8B and C). Na^+^ current recorded from NaTx36 treated channels at pulse 50 (shown as % of control) show that NaTx36 significantly decreased Na^+^ current at 5 Hz compared to 0.5 Hz (Šidák’s multiple comparisons test: 0.5 vs. 1 Hz mean difference = 4.93, adjusted *p* = 0.5097, 95% CI [–5.081, 14.94]; 1 vs. 5 Hz mean difference = 9.362, adjusted *p* = 0.0709, 95% CI [–0.6490, 19.37]; 0.5 vs. 5 Hz mean difference = 14.29, adjusted *p* = 0.0043, 95% CI [4.281, 24.30]). The data suggest that as stimulus frequency increases, NaTx36 cumulatively traps voltage sensors to stabilize channels in the inactivated state.

**Fig. 8.**
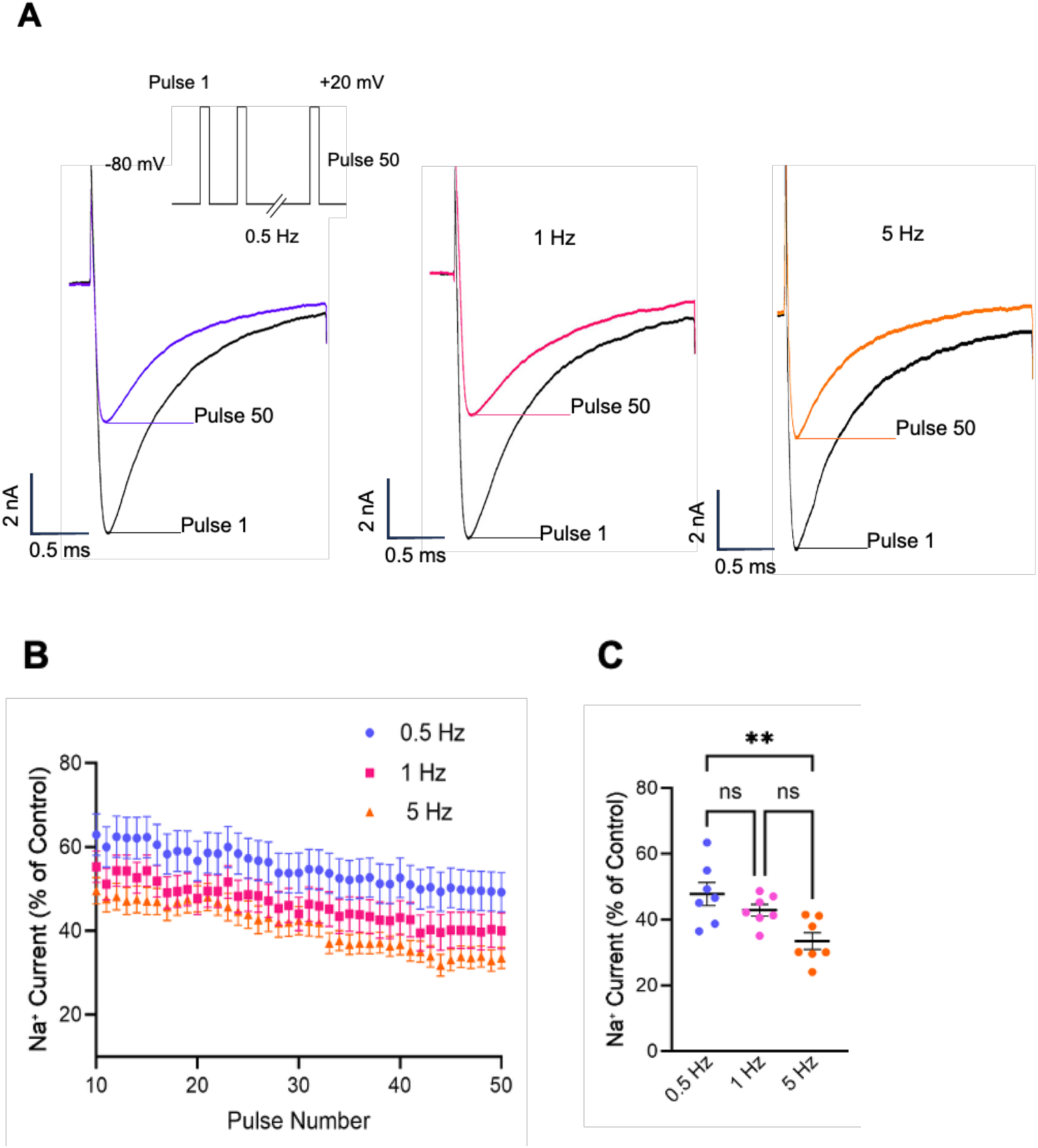
Frequency dependent effects of NaTx36 on OtNa_V_1.8. **A** Representative Na^+^ current traces recorded from OtNa_V_1.8 expressed in ND7/23 cells before (control, black) and after application of NaTx36 (1.39 µM) at three difference frequencies (0.5 Hz = purple; 1 Hz = pink, 5 Hz = orange). Protocol shown as inset. Cells were held at –80 mV and a train of 50, 8 ms depolarizing pulses to +20 mV was applied at frequencies of 0.5, 1.0, and 5.0 Hz. **B** The inhibitory effects of NaTx36 are frequency dependent. Na^+^ current was recorded at 0.5, 1.0, and 5.0 Hz before and after application of NaTx36 (1.39 µM). The peak Na^+^ current was normalized to the current from the first pulse. Normalized current recorded after treatment with NaTx36 is shown as % of control and plotted as a function of pulse number (*N* = 21 cells total, 7 cells tested at each frequency). **C** Normalized peak Na^+^ current recorded from NaTx36 treated channels at pulse 50 is shown as % of control for each frequency. NaTx36 exerted the greatest inhibition of Na^+^ current at 5 Hz (Šidák’s multiple comparisons test: 0.5 vs. 1 Hz mean difference = 4.93, adjusted *p* = 0.5097, 95% CI [–5.081, 14.94]; 1 vs. 5 Hz mean difference = 9.362, adjusted *p* = 0.0709, 95% CI [–0.6490, 19.37]; 0.5 vs. 5 Hz mean difference = 14.29, adjusted ***p* = 0.0043, 95% CI [4.281, 24.30]). Data points shown as mean ± SEM.

### NaTx36 stabilizes OtNa_V_1.8 channels in the slow inactivated state

The inhibitory effects of NaTx36 are use and frequency dependent, suggesting that the peptide exhibits state-dependent binding to OtNa_V_1.8. To test this, we compared the effects of NaTx36 on slow-inactivated and closed OtNa_V_1.8 channels (Fig. 9). Cells were held at –80 mV, followed by a conditioning pulse to –40 mV for 10 s to allow all channels to transition to inactivated states (Fig. 5A). Cells were returned to –80 mV for 100 ms to enable channels that were not bound by NaTx36 to recover from fast inactivation. To estimate channel availability, a test pulse to +20 mV was used to elicit Na^+^ currents. Peak Na^+^ current was measured before and after treatment with NaTx36 (Fig. 9B). NaTx36 significantly inhibited peak Na^+^ current density in slow inactivated OtNa_V_1.8 channels (mean difference = –660 pA/pF, SEM = ±30.31, *N* = 6, paired t test: t = 21.77, df = 5, *p* < 0.0001) (Fig. 9C). To measure effects on closed channels, cells were held at – 120 mV for 10 s followed by a test pulse to +20 mV (Fig. 9D). Compared to slow inactivated channels, NaTx36 had little effect on peak Na^+^ current density recorded from closed channels (mean difference = –26.67 pA/pF, SEM = ±7.15, *N* = 6, paired t test: t = 3.73, df = 5, *p* < 0.05) (Fig. 9E – F). Taken together, the results show that NaTx36 has a higher affinity for OtNa_V_1.8 channels in a slow inactivated state compared to closed channels.

**Fig. 9.**
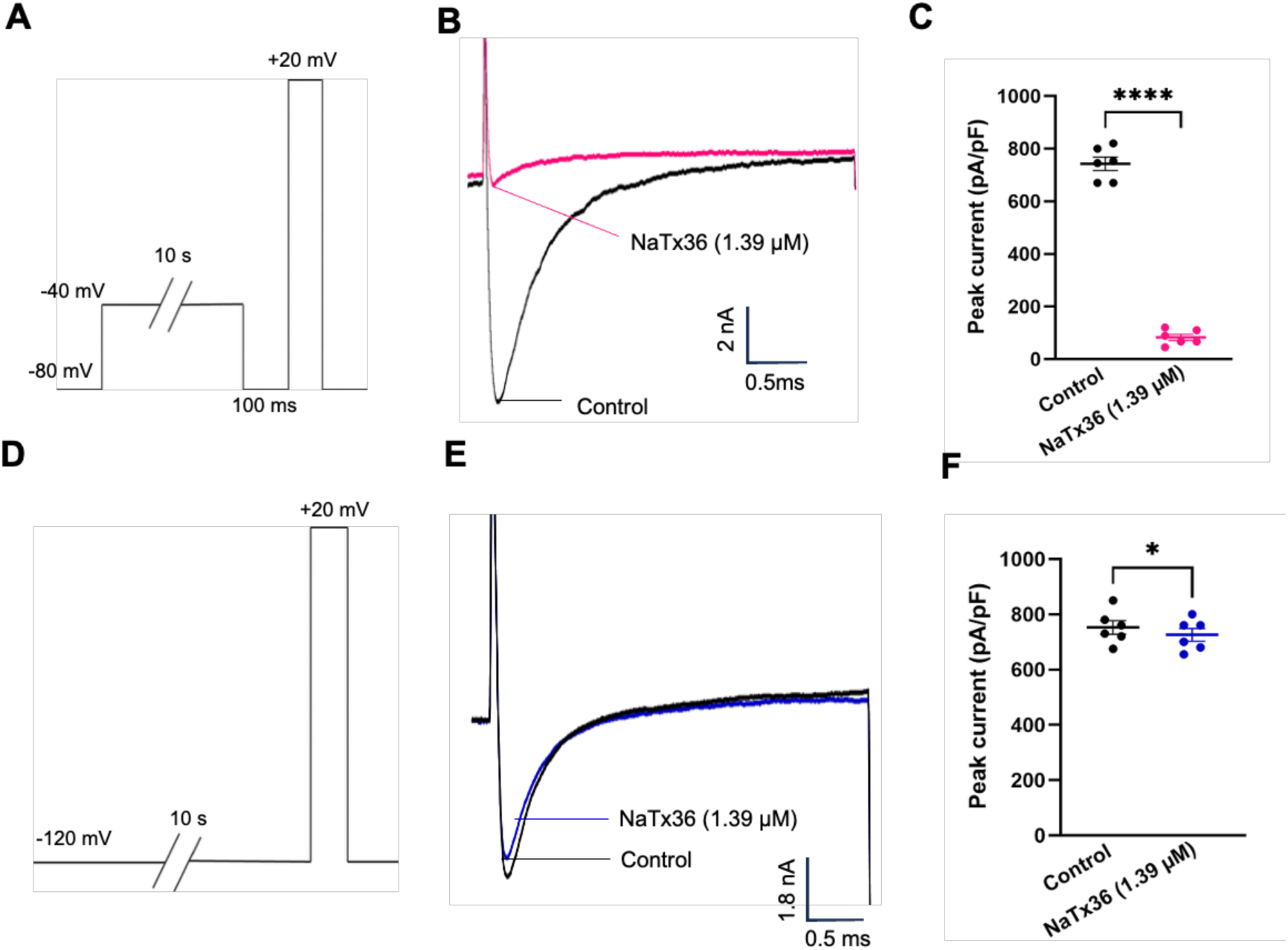
Effects of NaTx36 on slow-inactivated and closed OtNa_V_1.8 channels. **A** Voltage protocol for slow inactivated channels. Cells were held at –80 mV followed by a conditioning pulse to –40 mV for 10 s. Cells were then returned to –80 mV for 100 ms before a test pulse to +20 mV. **B** Current traces recorded before (black) and after (pink) the application of NaTx36 (1.39 µM). **C** Peak current density (mean difference = –660 pA/pF, SEM = ±30.31, *N* = 6, paired t test: t = 21.77, df = 5, \*\*\*\**p* < 0.0001). Data points shown as mean ± SEM. **D** Voltage protocol for testing closed channels. Cells were held at –120 mV for 10 seconds followed by a test pulse to +20 mV. **E** Current traces recorded before (black) and after (pink) the application of NaTx36 (1.39 µM). **D** Peak current density (mean difference = –26.67 pA/pF, SEM = ±7.15, *N* = 6, paired t test: t = 3.73, df = 5, * *p* < 0.05). Data points shown as mean ± SEM.

### NaTx36 reduces time course for OtNa_V_1.8 channels to enter slow inactivated state

To determine whether NaTx36 affects the time course for OtNa_V_1.8 channels to enter slow inactivated states, we measured the fraction of available Na^+^ current following conditioning pulses of increasing duration. Cells were held at –100 mV, followed by conditioning pulses to +20 mV that ranged from 100 ms to 12 s (Fig. 10A). Cells were then held at –100 mV for 20 ms to allow recovery from fast inactivation before a test pulse was applied to +20 mV (across 15 pulses). The fraction of current available plotted as a function of pulse number shows the development of inactivation in control and NaTx36 treated channels in response to conditioning pulses ranging from 100 to 12000 ms (Fig. 10B). NaTx36 decreased the time course for OtNa_V_1.8 channels to enter slow inactivated states compared to control channels. The time constant (tau, τ) for control = 5574.09 ms, and NaTx36 treated channels = 1987.04 ms (data were best fit to a logistic equation, *N* = 6 cells). A Two-way Repeated Measures ANOVA revealed an interaction between NaTx36 and pulse number: *F*(14, 140) = 2.449e+015, *p* < 0.0001. Sidak’s multiple comparisons test revealed that NaTx36 significantly decreased the time course for OtNa_V_1.8 channels to enter slow inactivated states from pulse 5 to 15, with the greatest effect between pulses 7 and 10 (Table 2). The decrease in the time course likely results from channels progressively entering slow inactivated states with increasing conditioning pulse duration.

**Table 2.**
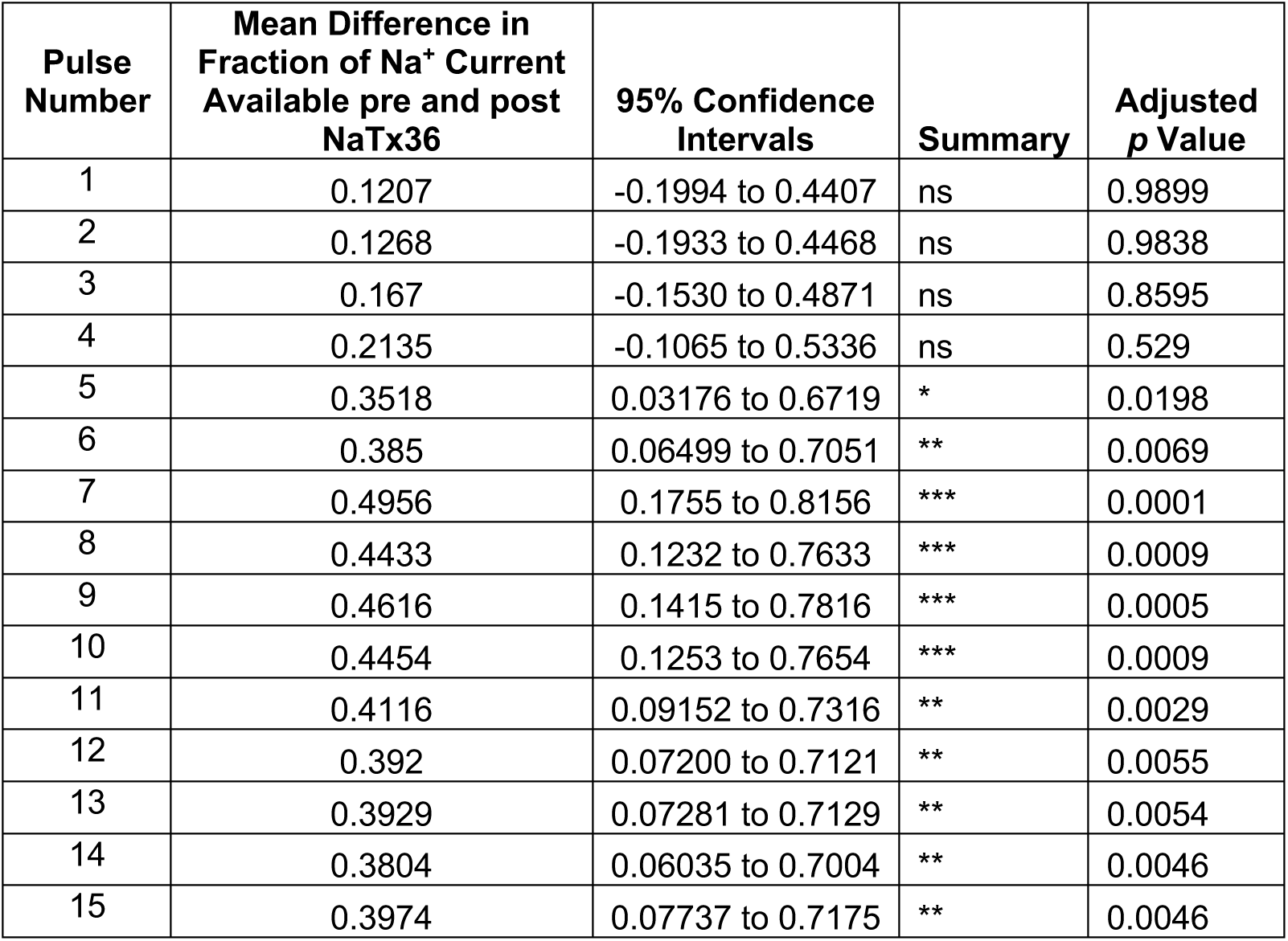
Šidák’s multiple comparisons test: time course for OtNa_V_1.8 channels entry into slow inactivated states.

| **Pulse Number** | **Mean Difference in Fraction of Na<sup>+</sup> Current Available pre and post NaTx36** | **95% Confidence Intervals** | **Summary** | **Adjusted *p* Value** |
|---|---|---|---|---|
| 1 | 0.1207 | -0.1994 to 0.4407 | ns | 0.9899 |
| 2 | 0.1268 | -0.1933 to 0.4468 | ns | 0.9838 |
| 3 | 0.167 | -0.1530 to 0.4871 | ns | 0.8595 |
| 4 | 0.2135 | -0.1065 to 0.5336 | ns | 0.529 |
| 5 | 0.3518 | 0.03176 to 0.6719 | * | 0.0198 |
| 6 | 0.385 | 0.06499 to 0.7051 | ** | 0.0069 |
| 7 | 0.4956 | 0.1755 to 0.8156 | *** | 0.0001 |
| 8 | 0.4433 | 0.1232 to 0.7633 | *** | 0.0009 |
| 9 | 0.4616 | 0.1415 to 0.7816 | *** | 0.0005 |
| 10 | 0.4454 | 0.1253 to 0.7654 | *** | 0.0009 |
| 11 | 0.4116 | 0.09152 to 0.7316 | ** | 0.0029 |
| 12 | 0.392 | 0.07200 to 0.7121 | ** | 0.0055 |
| 13 | 0.3929 | 0.07281 to 0.7129 | ** | 0.0054 |
| 14 | 0.3804 | 0.06035 to 0.7004 | ** | 0.0046 |
| 15 | 0.3974 | 0.07737 to 0.7175 | ** | 0.0046 |

**Fig. 10.**
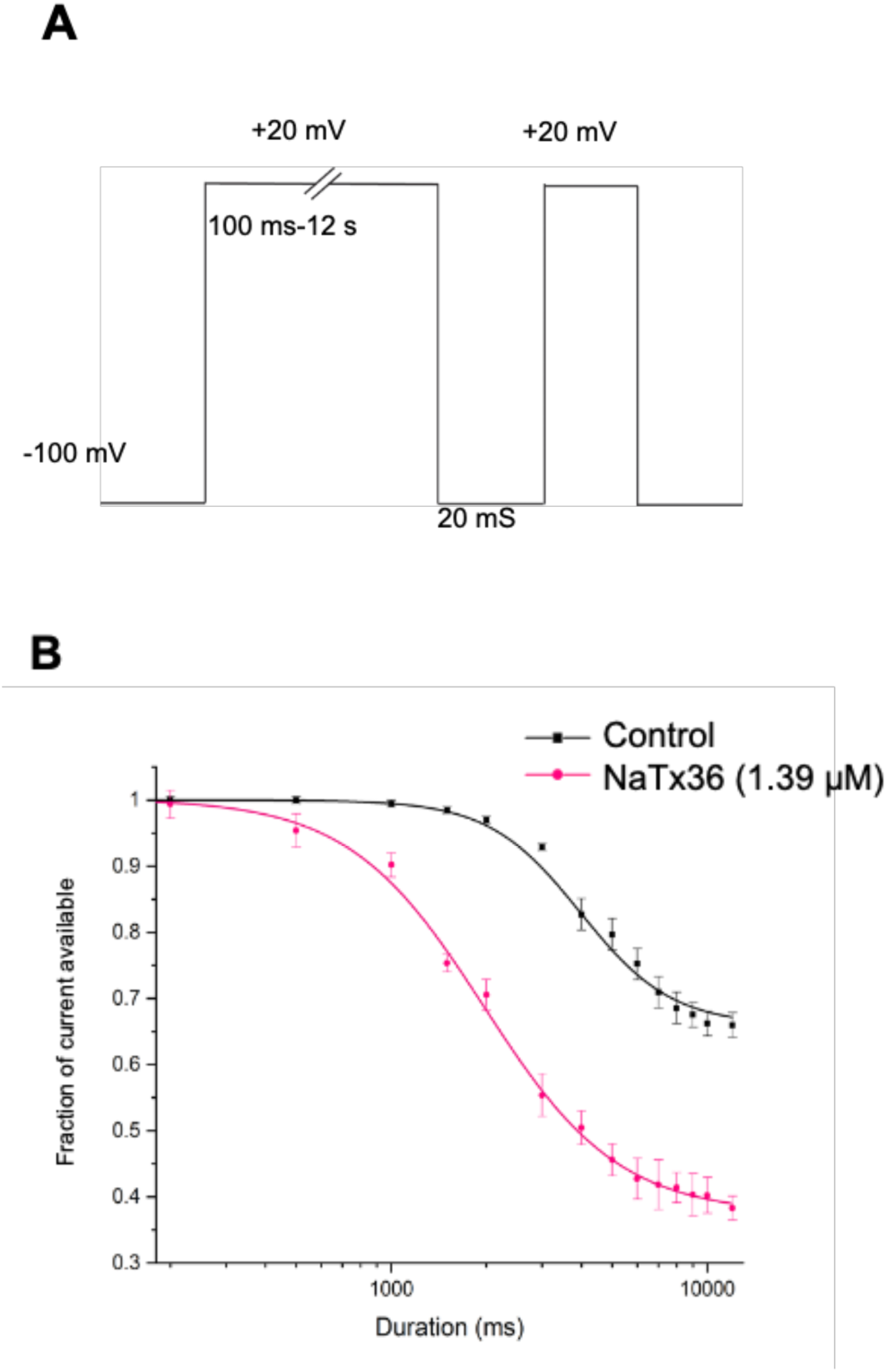
Effects of NaTx36 on the time course of OtNa_V_1.8 entry into slow inactivated state. **A** Voltage protocol. Cells were held at –100 mV, followed by conditioning pulses to +20 mV (duration ranged from 100 ms to 12 s). Cells were then held at –100 mV for 20 ms to allow recovery from fast inactivation before a test pulse was applied to +20 mV. **B** Fraction of current available as a function of time (across 15 pulses) shows the development of inactivation in control channels (black) and NaTx36-treated channels (1.39 µM, pink) by varying the duration of the pre-pulse from 100 to 12000 ms. The data were best fit to a logistic equation (time constant tau for control τ = 5574.09 ms, NaTx36 treated channels τ = 1987.04 ms), *N* = 6 cells. A Two-way Repeated Measures ANOVA revealed an interaction between NaTx36 and time: *F*(14, 140) = 2.449e+015, *p* < 0.0001.

### NaTx36 delays recovery of inactivated OtNa_V_1.8 channels

We measured the effects of NaTx36 on the time course for recovery of OtNa_V_1.8 channels from inactivation. Cells were held at –100 mV and then depolarized to a conditioning pulse at +20 mV for 50 ms (Fig. 11A). The cells were then hyperpolarized to –100 mV, with increasing inter-pulse duration from 1 to 2000 ms, before measuring the available current using a test pulse to +20 mV. A comparison of the fraction of current available for treated and untreated channels from 0.5 ms to 2 s shows that NaTx36 delays the recovery of OtNa_V_1.8 channels from inactivation. The time constant tau (τ) for control channels was 92 ms compared to 61 ms for NaTx36 treated channels, suggesting that NaTx36 treated channels recover from fast inactivation more quickly than control channels (Fig. 11B and C). However, while ∼99% of control channels have fully recovered from inactivation after 2 s, recovery of NaTx36 treated channels is delayed. After 2 s, the fraction of current available for NaTx36 treated channels is ∼50% (Fig. 11C). Data were recorded using a membrane holding potential of –100 mV, which would have removed fast inactivation but not slow inactivation. These data suggest that NaTx36 treated channels remain stabilized in a slow inactivated state longer than control channels. Our experiments measured recovery after 2 seconds, additional experiments would need to be conducted to determine how long it takes for channels to fully recover.

**Fig. 11.**
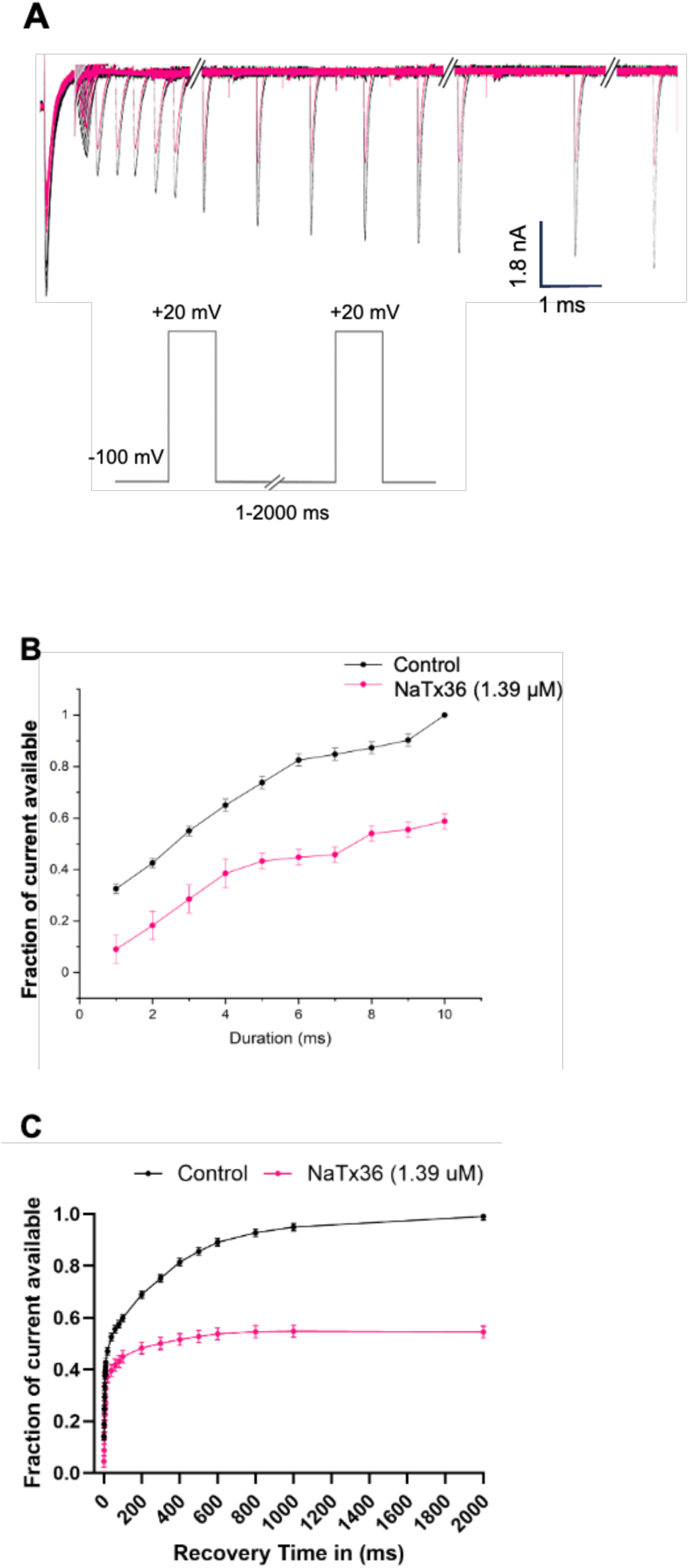
Effects of NaTx36 on the time course for recovery of OtNa_V_1.8 from inactivation. **A** Current traces show the recovery of channels following various time points from 1 to 2000 ms at a membrane holding potential of – 100mV, with NaTx36 (1.39 µM, pink) or without out NaTx36 (black). Inset shows the experimental protocol. Cells were held at –100 mV and then depolarized to a conditioning pulse at +20 mV for 50 ms. The cells were then hyperpolarized to –100 mV (with increasing inter-pulse duration from 1 to 2000 ms) before measuring the available current with a test pulse to +20 mV. The protocol was repeated every 2 s. **B** Normalized fraction of current available at the initial time points 1 to 10 ms. **C** Normalized fraction of current available from 1 to 2000 ms. Data points were best fit with a nonlinear curve (time constant tau for control τ = 92 ms, NaTx36 treated channels τ = 61 ms) (*N* = 6).

### Replacing amino acids in the OtNa_V_1.8 D_I_ S1 – S2 linker with corresponding amino acids from house mouse and human does not abolish the inhibitory effects of NaTx36

Computational structure models of NaTx36 bound to grasshopper mice OtNa_V_1.8 show that NaTx36 uses three sites to dock Na_V_1.8 [48]. The D_I_ S3 – S4 linker is the key site where NaTx36 docks to the channel and then traps the first gating charge in the S4 voltage sensor (Fig. 12, adapted from George et al., 2022). The D_I_ S1 – S2 linker and D_II_ S5 – SS1 pore loop are secondary binding sites that provide leverage for NaTx36 to trap the D_I_ S4 voltage sensor. A sequence alignment shows that residues at the D_I_ S3 – S4 linker and S4 voltage sensor are conserved across grasshopper mice, house mice, and human Na_V_1.8. This finding is exciting because it suggests that NaTx36 could potentially dock the human Na_V_1.8 D_I_ S3 – S4 linker and trap the S4 voltage sensor to inactivate the human channel. However, two residues at the D_I_ S1 – S2 linker differ across species. Residues R^149^T^150^ in house mice and humans are substituted with Q^149^N^150^ in grasshopper mice. To test whether Q^149^N^150^ can be replaced with corresponding residues from house mice and humans without altering the inhibitory effects of NaTx36, we measured the effects of NaTx36 on OtNa_V_1.8 D_I_ S1 – S2 mutants (Fig. 13). We replaced the OtNa_V_1.8 D_I_ S1 – S2 glutamine Q^149^ with arginine R, and asparagine N^150^ with threonine T (see Figure 12 for sequence alignment). Replacements Q^149^R and N^150^T did not abolish the inhibitory effects of NaTx36 (Fig. 13A). NaTx36 significantly inhibited the peak current density of the D_I_ Q^149^R, N^150^T mutant (mean difference = –468.3, SEM = ±20.72, *N* = 6, paired t test: t = 22.60, df = 5, *P* < 0.0001) (Fig. 13B). While residues at positions 149 and 150 differ among species, the aspartate at position 151 (D^151^) is conserved across grasshopper mice, house mice, and humans. To determine if D^151^ is critical for the inhibitory effects of NaTx36, we made a triple mutant (D_I_ S1 – S2 Q^149^R, N^150^T and D^151^N) by replacing the aspartate residue with asparagine (D^151^N) (Fig. 13C). The triple replacement did not abolish the effects of NaTx36. NaTx36 significantly decreased the current density of the D_I_ S1 – S2 Q^149^R, N^150^T, D^151^N mutant (mean difference = –515.3, SEM = ±33.39, *N* = 6, un-paired t test with Welch’s correction: t = 15.43, df = 9.71, *P* < 0.0001,) F test to compare variances (F = 1.42, DFn = 5, DFd = 5, P = 0.71) (Fig. 13D). These results agree with previously published chimeras of grasshopper mice Na_V_1.8 where each domain was systematically replaced with house mice domains. Electrophysiological assays testing the effects of AZ bark scorpion venom (which includes NaTx36) showed that replacing grasshopper mouse D_I_ with house mouse D_I_ had no effect on the capacity for venom to inhibit grasshopper mouse Na_V_1.8 [46]. However, replacing D_II_ with house mouse D_II_ abolished the inhibitory effects of venom on OtNa_V_1.8 [46]. These data suggest that NaTx36 could dock the house mouse D_I_ S1 – S2 and S3 – S4 linkers to trap the S4 voltage sensor but could not use the D_II_ S5 – SS1 pore loop for leverage.

**Fig. 12.**
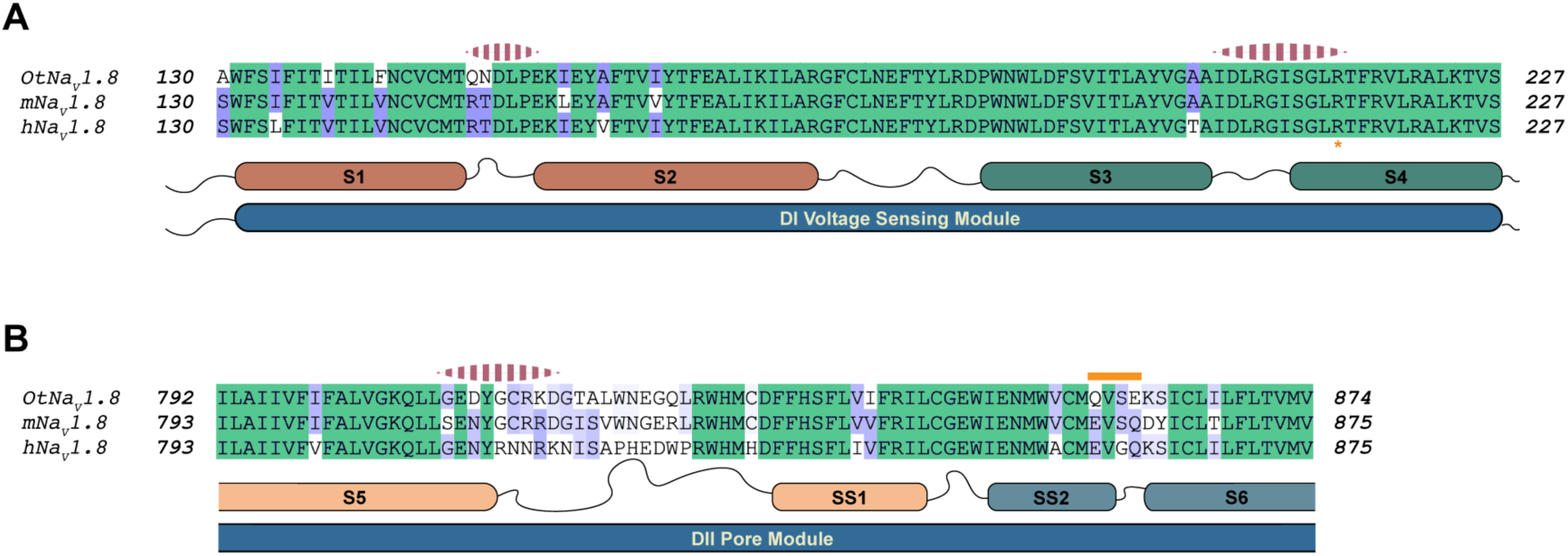
Partial Na_V_1.8 sequence from grasshopper mouse (OtNa_V_1.8) aligned with house mouse (mNa_V_1.8) and human (hNa_V_1.8). Figure adapted from George et al., 2022, *Frontiers in Pharmacology*. **A** Sequence from the Na_V_1.8 D_I_ voltage sensing module (amino acids between positions 130 to 227). Positions in the D_I_ S1 – S2 (site 2) and S3 – S4 (site 1) loops that serve as docking sites between NaTx36 and OtNa_V_1.8 are marked with red and white striped cylinders. **B** Sequence from the Na_V_1.8 D_II_ pore module (amino acid positions 792/793 to 874/875). Positions in the D_II_ S5 – SS1 loop (site 3) that serve as docking sites between NaTx36 and OtNa_V_1.8 are marked with red and white striped cylinders.

**Fig. 13.**
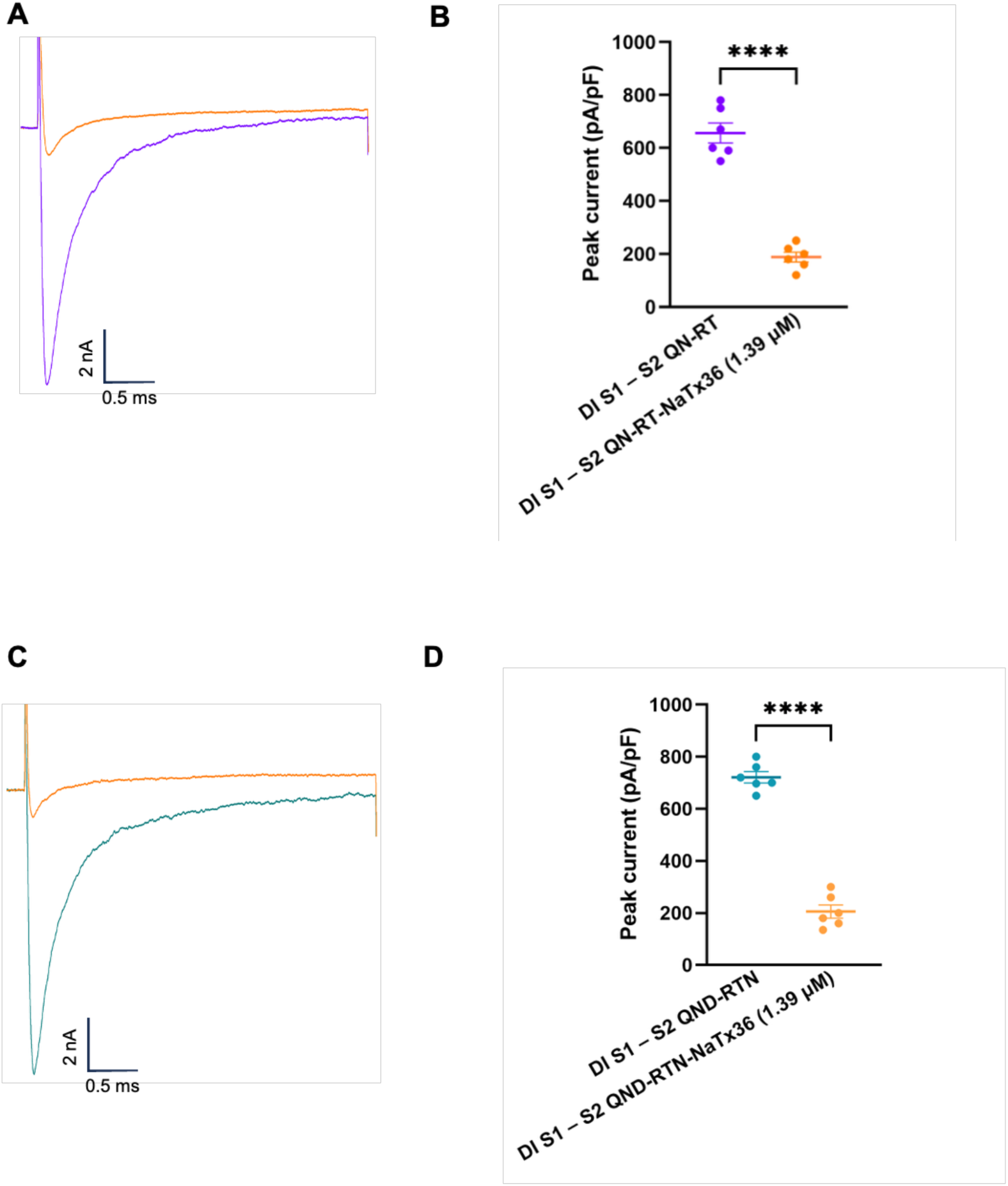
Effects of NaTx36 on OtNa_V_1.8 D_I_ S1 – S2 mutant channels. Currents were elicited from depolarizing steps from –80mV to +20 mV for 50 ms. **A** Whole cell current traces recorded from recombinant mutant OtNa_V_1.8 D_I_ S1 – S2 Q^149^R, N^150^T channels measured before and after Natx36 (1.39µM). **B** Peak Na^+^ current density for mutant channels before and after treatment with NaTx36 (mean difference = –468.3, SEM = ±20.72, *N* = 6, paired t test: t = 22.60, df = 5, \*\*\*\**P* < 0.0001). **C** Whole cell current traces of mutant OtNa_V_1.8 D_I_ S1 – S2 Q^149^R, N^150^T and D^151^N channels measured before and after Natx36 (1.39µM). **D** Peak Na^+^ current density for mutant channels before and after treatment with NaTx36 (mean difference = –515.3, SEM = ±33.39, *N* = 6, un-paired t test with Welch’s correction: t = 15.43, df = 9.71, \*\*\*\**P* < 0.0001,). F test to compare variances (F = 1.42, DFn = 5, DFd = 5, *P* = 0.71). Data points shown as mean ± SEM.

## DISCUSSION

AZ bark scorpions produce painful venom [40–43]. However, southern grasshopper mice are resistant to the pain [44, 45]. When grasshopper mice are stung, venom peptides inhibit Na_V_1.8 activity, blocking the action potentials that carry pain signals to the brain [46]. Results from this study show that the venom peptide NaTx36 inactivates recombinant grasshopper mouse OtNa_V_1.8 channels through a novel mechanism in which the peptide traps the VSD_I_ S4 voltage sensor in the activated state, leading to use-dependent slow inactivation that reduces available Na^+^ conductance.

### NaTx36 stabilizes OtNa_V_1.8 channels in the slow inactivated state

Slow inactivation is a biophysical process that reduces available Na^+^ conductance through channels over time scales ranging from hundreds of milliseconds to seconds [8–11]. Studies of TTX-R Na^+^ currents recorded from rodent sensory neurons showed that channels enter slow inactivated states in response to low frequency stimulation, causing a use dependent reduction in Na^+^ conductance that dampens neuronal excitability [57–60]. Blair and Bean showed that Na_V_1.8 TTX-R currents recorded from rodent sensory neurons exhibited hyperpolarized voltage-dependence of slow inactivation compared to fast inactivation [39]. Channels entered slow inactivated states in response to moderate depolarizations (−40 to −20 mV) and low frequencies (1.0 HZ) that simulated physiological stimuli. We found that NaTx36 stabilizes heterologously expressed OtNa_V_1.8 channels in slow inactivated states while having little effect on closed channels. At a concentration of 1.39 µM, slow inactivation of OtNa_V_1.8 channels was ∼90% complete after a 10-second conditioning pulse to −40 mV. In addition, the effects of NaTx36 on OtNa_V_1.8 inactivation are use and frequency dependent. The peptide reduces Na^+^ current density in OtNa_V_1.8 channels in response to repeated stimulation at frequencies ranging from 0.5 to 5.0 Hz, with the greatest effect at 5.0 Hz. Moreover, NaTx36 treated channels enter slow inactivated states approximately three times faster than control channels, and the treated channels recover more slowly. After 2 seconds, only ∼50% of NaTx36 treated channels had recovered compared to ∼99% of control channels. Previous studies have shown that hyperpolarizing membrane potentials are required for slow inactivated channels to transition back to resting states [8, 11]. Here, we show that membrane potentials of −140 and −120 mV relieve the inhibitory effects of NaTx36, supporting our hypothesis that the peptide stabilizes channels in slow inactivated states. However, hyperpolarizing membrane potentials did not abolish the capacity for NaTx36 to activate OtNa_V_1.8 channels near resting membrane potentials. This finding suggests that the peptide remains bound to the D_I_ S4 voltage sensor following hyperpolarization. Future work should measure the dissociation constant (K_D_) for NaTx36 to better understand how tightly the peptide binds OtNa_V_1.8.

Collectively, the results from this report show that NaTx36 stabilizes OtNav1.8 channels in a slow inactivated state, causing a progressive decrease in Na^+^ conductance. Thus, it is plausible that NaTx36 contributes to the adaptation of action potential firing in grasshopper mice DRG neurons following exposure to AZ bark scorpion venom [46]. Blair and Bean showed that slow inactivation of TTX-R NaV1.8 current is a mechanism that contributes to adaptation of AP firing in nociceptive sensory neurons [39]. Repetitive stimulation of rodent nociceptors with current injections or capsaicin produced fast adaptation of AP firing. Based on their findings, Blair and Bean proposed that drugs which tightly bind TTX-R channels in the slow inactivated state should block AP firing in nociceptive neurons by initiating slow inactivation in response to moderate stimulation [39]. Studies investigating the analgesic properties of cannabidiol (CBD) provide support for this proposition [61]. CBD inhibited repetitive AP firing in mouse primary sensory DRG neurons by stabilizing TTX-R Na_V_1.8 channels in the slow inactivated state. DRG neurons treated with 2.0 µM CBD were less excitable and more likely to enter depolarization block than under control conditions. While CBD inhibited both TTX-R and TTX-sensitive (TTX-S) Na^+^ currents in a use-dependent manner, CBD showed stronger state-dependent binding to TTX-R channels in the slow inactivated state. Moreover, the voltage-dependence of slow inactivation for TTX-R channels was hyperpolarized compared to fast inactivation. TTX-R channels entered slow inactivated states quickly in response to moderate depolarizing potentials (−40 mV), suggesting that CBD has a strong affinity for the slow inactivated state of TTX-R channels. Sheets et al. investigated the analgesic properties of lacosamide on TTX-R Na^+^ currents (Na_V_1.8-type channels) recorded from rat DRG and found that the functionalized amino acid inhibited repetitive AP firing by stabilizing Na_V_1.8 channels in the slow inactivated state [62]. Lacosamide exhibited a strong affinity for binding Na_V_1.8 channels in the slow inactivated state (16.0 µM) compared to channels in the resting state that were 257-fold less sensitive. In contrast, the anticonvulsant carbamazepine and the local anesthetic lidocaine exhibited greater affinity for binding Na_V_1.8 in the resting state. Given that the slow inactivation properties of TTX-R Na_V_1.8 channels are critical for adaptation of nociceptive sensory neurons, Sheets et al. proposed that pharmacological agents which preferentially stabilize Na_V_1.8 channels in slow inactivated states over resting states may provide effective pain therapeutics by decreasing repetitive firing of nociceptors that are chronically depolarized. NaTx36 preferentially stabilizes OtNa_V_1.8 channels in the slow inactivated state compared to the resting state, leading to use-dependent reduction in TTX-R Na^+^ current. Thus, it is likely that NaTx36 contributes to the venom-mediated block of AP firing in grasshopper mice nociceptors that we previously reported [46]. However, this study did not examine the effects of NaTx36 on grasshopper mice small-diameter nociceptive neurons. Future work should examine the effects of NaTx36 on grasshopper mice nociceptor excitability to connect slow inactivation of Na_V_1.8 channels with a reduction in repetitive AP firing.

### Voltage-sensor trapping underlies use-dependent slow inactivation

We previously showed that NaTx36 shifts the voltage dependence of activation to hyperpolarized membrane potentials [48]. Here, we show that NaTx36 shifts the half-maximal conductance (V_1/2_) of channels by −11.88 ± 0.35 mV; treated channels begin to open around −45 mV while untreated channels begin to open around −25 mV (Fig. 2C and D). Scorpion peptide toxins that modify the voltage dependence of Na_V_ gating (i.e., gating modifiers) are typically categorized as belonging to either the α or β class of venom peptides depending on the channel binding site and effect on gating [49–51]. Scorpion β-peptides trap the D_II_ S4 voltage sensor in the activated conformation, which hyperpolarizes the voltage-dependence of activation and opens channels near resting membrane potential [52]. Scorpion α-peptides trap the D_IV_ S4 in the deactivated position to block fast inactivation [55, 63, 64]. The β- and α-peptides work synergistically to open channels and hold them open, respectively, causing spontaneous, prolonged action potentials. Here, we show that NaTx36 functions like a typical scorpion β-peptide toxin by trapping a voltage sensor in the activated position to open channels at hyperpolarized membrane potentials (Fig. 3). NaTx36-treated OtNa_V_1.8 channels produced Na^+^ current at −40 mV, a membrane potential at which Na_V_ do not typically produce current.

NaTx36 functions like a β-peptide to hyperpolarize OtNa_V_1.8 activation. However, NaTx36 exhibits a novel binding motif that is shifted counter-clockwise compared to previously reported β-peptides. Scorpion β-peptides are reported to bind to three sites on Na_V_. The wedge-shaped peptides dock a solvent accessible cleft formed by the D_II_ S1 – S2 and S3 – S4 linkers, and the adjacent D_III_ SS2 – S6 pore loop [54, 65] (canonical binding site shown in Fig. 1A). We previously reported computational structural models showing that NaTx36 docks a solvent accessible cleft formed by the D_I_ S1 – S2 and S3 – S4 linkers, and the adjacent D_II_ SS2 – S6 pore loop [48]. This docking conformation enables the NaTx36 residue Q^41^ to bind the first gating charge R^215^ in the OtNa_V_1.8 D_I_ S4 voltage sensor. Electrophysiological data showed that mutating the first gating charge in the OtNa_V_1.8 D_I_ voltage sensor abolished the inhibitory effects of NaTx36, while mutating the corresponding gating charge in the D_II_ voltage sensor had no effect on NaTx36 [48]. In this report, we show that the D_III_ and D_IV_ voltage sensors are not targets of NaTx36 and do not play a role in voltage sensor trapping (Fig. 4). This finding confirms that NaTx36 exclusively traps the D_I_ voltage sensor. While there are examples of venom peptides that target Na_V_1.8, we are unaware of any other venom peptides that trap the D_I_ S4 voltage sensor. For example, Protoxin-I (ProTx-I) is a peptide toxin in the venom of the Peruvian green velvet tarantula (*Thrixopelma pruriens*) that exhibits analgesic properties [66, 67]. ProTx-1 inhibits Na_V_1.8 by targeting the D_II_ S3 – S4 linker, shifting the voltage-dependence of activation to depolarized membrane potentials. Ultimately, ProTx-I prevents movement of the S4 voltage sensor, stabilizing the channel in the closed state. µ-EPTX-Na1a (Na1a) is a peptide from the Chinese cobra (*Naja atra*) that also exhibits analgesic properties [68]. Na1a blocks Na_V_1.8 currents by depolarizing the voltage-dependence of activation and repolarizing steady-state inactivation. While Na1a is characterized as a gating modifier and not a pore blocker, the binding site on Na_V_1.8 has not been reported. In contrast to peptides that exhibit analgesic properties, β-theraphotoxin-Eo1a is a venom peptide from the Tanzanian black and olive baboon tarantula (*Encyocratella olivacea*) that causes spontaneous pain-related behavior in house mice [69]. Eo1a has been shown to bind Na_V_1.8 at the D_II_ S3 – S4 linker, hyperpolarizing the voltage-dependence of activation to open channels near resting membrane potentials.

### NaTx36 binding sites 1 and 2 on OtNa_V_1.8 are conserved in humans

Diverse species produce venoms containing peptide toxins that target Na_V_ [49, 50, 69–75]. Because many peptide toxins bind voltage sensors to modulate Na_V_ gating activity, they have provided useful tools for studying the structure and function of Na_V_, particularly voltage sensors and fast inactivation gating mechanisms [52, 54, 55, 64, 76, 77]. Peptide toxins that modify Na_V_1.8 gating (i.e., gating modifier peptides) have advanced efforts to understand how Na_V_1.8 gating mechanisms produce unique sodium currents [68, 69, 72, 78–80]. More recently, gating modifier peptides have been explored as templates for drug design [81, 82]. Protoxin I from Peruvian green velvet tarantula venom has potential analgesic properties because it inhibits human Na_V_1.8 opening by shifting the voltage dependence of activation to depolarized membrane potentials [67]. The cryo-EM structure of Protoxin I bound to human Na_V_1.8 showed that Protoxin I binds the voltage-sensing domain II (VSD_II_) S3 – S4 linker, which prevents movement of the S4_II_ voltage sensor during activation [66]. In contrast, NaTx36 traps the D_I_ voltage sensor to stabilize OtNa_V_1.8 in the slow inactivated state. Computational structural modeling showed that NaTx36 has three binding sites on OtNa_V_1.8 [48]. Binding site 1 at the OtNa_V_1.8 D_I_ S4 voltage sensor and S3 – S4 linker adjacent to the voltage sensor are conserved across grasshopper mice, house mice, and humans. However, binding site 2 at the D_I_ S1 – S2 linker differs across species. We replaced amino acids in the OtNa_V_1.8 D_I_ S1 – S2 linker with corresponding amino acids from house mice and human Na_V_1.8. The mutations did not alter the inhibitory effects of NaTx36 on OtNa_V_1.8. Given that the D_I_ S4 voltage sensor and S3 – S4 linker adjacent to the voltage sensor are conserved across grasshopper mice, house mice, and humans, it is plausible that NaTx36 could be re-designed to dock and trap the human Na_V_1.8 S4 voltage sensor to block pain in humans.

### Summary and Significance

Activation of Na_V_1.8 generates the action potentials that carry pain signals to the brain; inactivation terminates the action-potential driven pain signals [17, 19–21]. Slow inactivation of Na_V_1.8 currents is a process that reduces available Na^+^ conductance over time scales of hundreds of milliseconds to seconds, contributing to the adaptation of action potential firing in nociceptive sensory neurons [39]. By studying Na_V_1.8 in predatory mice that consume scorpions, we discovered NaTx36, a venom peptide that stabilizes OtNa_V_1.8 in the slow inactivated state [47, 48]. In this report, we show that NaTx36 inactivates grasshopper mouse Na_V_1.8 through a novel mechanism in which the peptide traps the VSD_I_ S4 voltage sensor in the activated state, leading to use-dependent reduction in TTX-R Na^+^ current. Our data show that NaTx36 uses voltage-sensor trapping to activate OtNav1.8 and then stabilize the channels in the slow inactivated state. Na_V_1.8 activity is linked to neuropathic and inflammatory pain, highlighting the potential for Nav1.8 to serve as a drug target [20, 21, 26–34]. However, the biophysical mechanisms that regulate Na_V_1.8 gating are not completely understood, particularly the mechanisms that regulate transition from activation to slow inactivation [23]. Interactions between NaTx36 and OtNav1.8 provide a powerful system for identifying links between activation and slow inactivation. Pharmacological agents that stabilize NaV1.8 channels in slow inactivated states provide a strategy for developing therapeutics that decrease repetitive firing of chronically depolarized nociceptors [39, 62]. NaTx36 use-dependently reduces OtNa_V_1.8 Na^+^ current in response to moderate stimulation. Given that NaTx36 binding sites 1 and 2 are conserved in human Na_V_1.8, the peptide provides an ideal template for developing therapeutics that block chronic nociceptor firing and pain signaling.

## METHODS

### Toxin Peptide Synthesis

Peptide toxin NaTx36 was chemically synthesized by SB-PEPTIDE (SmartBioscience SAS, France) using the amino acid sequence of peptide primary structures previously determined [83]. Peptides were assembled stepwise using Fmoc-based Solid Phase Peptide Synthesis (SPPS) on a PTI Symphony synthesizer on resin. The Fmoc protecting group was removed using 20% piperidine in DMF and free amine was coupled using tenfold excess of Fmoc amino acids and HCTU/DIEA activation in NMP/DMF (3×15 min). Linear peptides were de-protected and cleaved from the resin with a cleavage cocktail, then precipitated out in cold diethyl ether. The resulting white solids were washed twice with diethyl ether and re-suspended. Oxidative folding of the crude linear peptides was conducted at room temperature (RT) in oxidative conditions. Final peptides were purified using Reverse-Phase High Performance Liquid Chromatography (RP HPLC). Samples were injected into a C18 column (150 x 4.6 mm, 130 Å, 2.5 µm) using the following gradient:

| Time (min) | %B |
|---|---|
| 0 | 5 |
| 2 | 5 |
| 22 | 60 |
| 22.1 | 95 |
| 27 | 95 |

Buffer A = 0.1% TFA in H20 and Buffer B = 0.1% TFA in acetonitrile. Peptides were controlled by ESI-HRMS and HPLC on Agilent systems, then freeze-dried. SB-PEPTIDE confirmed the mass using Liquid Chromatography Mass Spectrometry (LC MS) (copies of the SB-PEPTIDE Certificate of Analysis, HPLC, and MS data available upon request). Peptides were quantified using OD280 and checked using Nanodrop at 205 nM wavelength. The purity, intact mass and amino acid sequence of each peptide was then validated using HPLC, LC MS, and bottom-up MS/MS, respectively.

### LC-MS validation of synthetic toxin peptides

BioPharma Finder 4.1 (Thermo Scientific) was used for deconvoluting the intact mass spectrum of synthetic peptide toxins (NaTx36), using the Xtract algorithm to calculate the monoisotopic mass. A fit factor of 0.65 was applied together with a signal-to-noise ratio cutoff of 3. Bottom-up proteomics data were searched using the SEQUEST algorithm included in Proteome Discoverer 4.0 (Thermo Scientific) against a custom database containing the non-processed sequence (i.e., signal peptide included) of (NaTx36). The following search parameters were used in SEQUEST: precursor mass tolerance 10 ppm; fragment mass tolerance 0.1 Da; carbamidomethylation as dynamic modification of Cysteines.

### Mass spectrometry-base validation of synthetic toxin peptides

The intact form of the synthetic peptide toxin NaTx36 was analyzed after proteolysis to confirm the primary structure and the absence of modifications using liquid chromatography on-line coupled to mass spectrometry (LC-MS). All mass spectrometry measurements were performed on an Orbitrap Eclipse mass spectrometer (Thermo Scientific, San Jose, CA), while liquid chromatography analysis of the whole toxin or its proteolytic peptides was carried out using an Ultimate 3000 UHPLC chromatographic system (Thermo Scientific). For all LC-MS runs, the mobile phases were composed as follows: mobile phase A, 5% acetonitrile (v/v) and 0.2% formic acid (v/v) in water; mobile phase B, 5% water (v/v) and 0.2% formic acid (v/v) in acetonitrile. All solvents were LC-MS grade. For intact mass determination, the synthetic sample was desalted using C4 ZipTips (MilliporeSigma, St. Louis, Missouri) and about 200 ng were loaded onto a nanobore column (100 µm x 200 mm) in-house packed with PLRP-S (Agilent, Santa Clara, California). Separation was conducted using a 45 min gradient, and electrosprayed toxin cations were detected over a 400-2000 *m/z* window using 120,000 resolving power (at *m/z* 200), with the Orbitrap Eclipse set in “protein mode”. For bottom-up proteomics, 5 µg of sample were dissolved in 8 M guanidinium chloride and denatured by heating at 100 °C for 30 minutes. Disulfide bond reduction was then performed using 200 mM tris(2-carboxyethyl)phosphine for 30 min at 100 °C, and was followed by Cys alkylation incubating the sample with 25 mM iodoacetamide for 20 min at 37 °C in the dark. Guanidinium chloride was then diluted to 0.5 M using 100 mM Tris-HCl at pH 8.5 and the sample was digested using 0.4 µg of trypsin for 18 hours at 37 °C under shaking. Proteolytic peptides were desalted using a C18 spin column (Thermo Scientific) according to the manufacturer’s instructions. LC-MS experiments were based on a commercial trap and analytical nanobore C18 column (Acclaim PepMap, 75 µm x 150 mm, Thermo Scientific) and separation was conducted over a 45 min gradient. The Orbitrap Eclipse was operated in “peptide mode” using a Top-S data-dependent acquisition method (3 s cycle); broadband spectra were collected over a 375-2000 *m/z* window using 120,000 resolving power (at *m/z* 200), while peptides were fragmented via higher-energy collisional dissociation (NCE=35%) and tandem mass spectra were recorded in the Orbitrap at 15,000 resolving power (at *m/z* 200). Dynamic exclusion was set to 30 seconds.

### Culture and Transfection of ND7/23 Cells

Venom and NaTx36 samples were screened for inhibitory activity against a recombinant Nav1.8 clone from grasshopper mice. The gene encoding *O. torridus* Nav1.8 was inserted into a plasmid with a fluorescent marker (pcDNA3.1-EGFP) for expression in a hybrid cell line (ND7/23). The recombinant Nav1.8 clone is referred to as OtNav1.8. ND7/23 cells were purchased from Novagene [European Collection of Cell Cultures (ECCC), Salisbury, UK] and cultured under standard conditions according to guidelines provided by the ECCC (37 °C in a humidified incubator supplying 5% CO_2_, in Dulbecco’s modified Eagle medium supplemented with 10% fetal bovine serum and 1% penicillin-streptomycin). For patch clamp recording (see below), ND7/23 cells were plated on cover glass chips treated with 0.01% Poly-L-lysine (Sigma, St. Louis, MO, USA). Plated cells were transfected with plasmids encoding α-, β1-, and β2-OtNav1.8 subunits genetically linked to NH2-terminal eGFP using Lipofectamine 3000 reagent (L3000015, Invitrogen, Carlsbad, CA, USA), as described in the manufacturer’s protocol. In brief, 60% confluent cells in a 35-millimeter dish were treated with 14 μg of total plasmid cDNA for 24–48 h. Cells exhibiting green fluorescence were used for patch clamp recording.

### Electrophysiology Recording

Whole-cell patch clamp electrophysiology was used to record the effects of venom and peptide toxins on OtNa_V_1.8 Na^+^ current expressed in ND7/23 cells. Lyophilized venom and toxin peptide samples were hydrated in sterile, double distilled water to make stock solutions. Concentrations of stock solutions were confirmed using the average of three nanodrop readings. Samples of venom and peptide toxins were then diluted in external bath solution (containing in mM: 140 NaCl, 3 KCl, 1 MgCl_2_, 1 CaCl_2_, and 10 HEPES; pH was adjusted to 7.3 with NaOH) to the desired final concentration. Tetrodotoxin (TTX; 500 nM) was added to the bath solution when recording recombinant OtNa_V_1.8 currents from ND7/23 cells to remove TTX-sensitive Na^+^ currents. The whole-cell membrane currents were recorded at room temperature (21–24°C) using a low noise patch clamp amplifier (Axopatch 200B) interfaced via a Digidata 1550B system to a PC running the pClamp 11 software (Axon Instruments, Molecular Devices, San Jose, CA, USA). All currents were filtered at 1 kHz. Patch pipettes were pulled from borosilicate glass capillaries (World Precision Instruments, Inc., FL, USA) using either a P-97 or P-1000 Flaming/Brown micropipette puller (Sutter Instrument, Novato, CA, USA) and fire-polished on a micro-forge (MF-830; Narishige Scientific Instrument, Japan). The initial resistance was 3–5 MΩ when filled with the pipette internal solution (containing in mM: 140 CsF, 10 NaCl, 1.1 EGTA, and 10 HEPES; pH adjusted to 7.3 with CsOH). Current traces were evoked by a 100-millisecond depolarizing potential of +20 mV from the holding potential at −80 mV. Current–voltage curves were generated by voltage-clamp protocols consisting of a holding potential of −80 mV followed by a series of 100-millisecond depolarizations from −80 to +60 mV in 5-millivolt increments. In the hyperpolarization experiments, the current–voltage curve was generated by voltage-clamp protocols consisting of a holding potential of −120 mV for 30 milliseconds followed by a series of 100-millisecond depolarizations from −80 to +60 mV in 5-millivolt increments. All venom and venom protein effects were compared to baseline values obtained in vehicle (bath solution) in the same cell. After control responses were obtained, samples of either venom or peptide toxin NaTx36 (concentrations ranging from 0.1 to 25 µg/mL) were added to the chamber (either 87 or 250 µL total volume) and protocols were repeated. The pClamp 11.1 software (Axon Instruments, Molecular Devices) was used for signal acquisition and analysis. The data were filtered at 1kHz and digitized at 1kHz using a data acquisition interface 1550B (Axon Instruments, Molecular Devices, San Jose, CA, USA). The whole cell capacitance transient and series resistances were compensated (50–60%).

### Statistics

Data were analyzed and plotted using ClampFit 11.1 (Molecular Devices), GraphPad Prism 9 (GraphPad Software, Inc., San Diego, CA, USA), and OriginPro 2021b (OriginLab Corp. Northampton, USA). Summarized whole-cell current data are reported as the mean ± SEM of the OtNa_V_1.8 current density. Summarized data were compared using either Student’s unpaired t-test, paired t-test, or repeated measures ANOVA with *p* < 0.05 considered significant. The half inhibitory concentration (IC_50_) of NaTx36 on OtNa_V_1.8 channels was estimated by fitting the data to a Hill equation [*y* = *A1 + (A2 - A1)/(1 + 10^ ((Log X0 – X) * p))*] where *A1* = bottom asymptote, *A2* = top asymptote, *Log X0* = center, and *p* = Hill slope.

### Site-directed Mutagenesis

Site-directed mutagenesis was conducted to introduce mutations into the DI voltage sensor, the DII pore module, and the outermost gating charges in the DIII and DIV S4 voltage sensors of the OtNav1.8 recombinant channel. Mutations were introduced using either Agilent QuikChange II (Agilent Technologies, Inc., Santa Clara, CA) or New England Biolabs Q5 (Ipswich, MA) site-directed mutagenesis kits, according to the manufacturer’s protocol. PCR products were used to transform DH5α competent cells (New England Biolabs). Mutations were confirmed using sanger sequencing.

## Additional Information

### Data Access

Data available upon request.

## Acknowledgements

We thank Hong Bao for technical support preparing mutant channels.

## References

1. Ahern, C.A., et al., The hitchhiker’s guide to the voltage-gated sodium channel galaxy. The Journal of general physiology, 2016. 147(1): p. 1–24.

2. Catterall, W.A., Cellular and molecular biology of voltage-gated sodium channels. Physiological Reviews, 1992. 72(Suppl 4): p. S15–S48.

3. Catterall, W.A., From ion currents to molecular mechanisms: the structure and function of voltage-gated sodium channels. Neuron, 2000. 26: p. 13–25.

4. Hodgkin, A.L. and A.F. Huxley, A quantitative description of membrane current and its application to conduction and excitation in nerve. J Physiol, 1952. 117(4): p. 500–44.

5. Capes, D.L., et al., Domain IV voltage-sensor movement is both sufficient and rate limiting for fast inactivation in sodium channels. J Gen Physiol, 2013. 142(2): p. 101–12.

6. Kellenberger, S., T. Scheuer, and W.A. Catterall, Movement of the Na+ channel inactivation gate during inactivation. J Biol Chem, 1996. 271(48): p. 30971–9.

7. West, J.W., et al., A cluster of hydrophobic amino acid residues required for fast Na(+)-channel inactivation. Proc Natl Acad Sci U S A, 1992. 89(22): p. 10910–4.

8. Vilin, Y.Y. and P.C. Ruben, Slow inactivation in voltage-gated sodium channels. Cell Biochemistry and Biophysics, 2001. 35: p. 171–190.

9. Gawali, V.S. and H. Todt, Chapter Thirteen - Mechanism of Inactivation in Voltage-Gated Na+ Channels, in Current Topics in Membranes, J.F. Robert and N. Sergei Yu, Editors. 2016, Academic Press. p. 409–450.

10. Ghovanloo, M.R., et al., Chapter Fifteen - Physiology and Pathophysiology of Sodium Channel Inactivation, in Current Topics in Membranes, J.F. Robert and N. Sergei Yu, Editors. 2016, Academic Press. p. 479–509.

11. Ulbricht, W., Sodium channel inactivation: molecular determinants and Modulation. Physiological Review, 2005. 85: p. 1271–1301.

12. Basbaum, A.I., et al., Cellular and Molecular Mechanisms of Pain. Cell, 2009. 139(2): p. 267–284.

13. Cavanaugh, D.J., et al., Distinct subsets of unmyelinated primary sensory fibers mediate behavioral responses to noxious thermal and mechanical stimuli. Proceedings of the National Academy of Sciences, 2009. 106(22): p. 9075–9080.

14. Le Pichon, C.E. and A.T. Chesler, The functional and anatomical dissection of somatosensory subpopulations using mouse genetics. Frontiers in Neuroanatomy, 2014. 8(21): p. 1–18.

15. Peirs, C. and R.P. Seal, Neural Circuits for Pain: Recent Advances and Current Views. Science, 2016. 354(6312): p. 578–583.

16. Catterall, W.A., A.L. Goldin, and S.G. Waxman, International Union of Pharmacology. XLVII. Nomenclature and structure-function relationships of voltage-gated sodium channels. Pharmacological Reviews, 2005. 57: p. 397–409.

17. Blair, N.T. and B.P. Bean, Roles of Tetrodotoxin (TTX)-Sensitive Na+ Current, TTX-Resistant Na+ Current, and Ca2+ Current in the Action Potentials of Nociceptive Sensory Neurons. The Journal of Neuroscience, 2002. 22(23): p. 10277–10290.

18. Akopian, A.N., L. Sivilotti, and J.N. Wood, A tetrodotoxin-resistant voltage-gated sodium channel expressed by sensory neurons. Nature, 1996. 379(6562): p. 257–62.

19. Renganathan, M., T.R. Cummins, and S.G. Waxman, Contribution of Na+ 1.8 Sodium Channels to Action Potential Electrogenesis in DRG Neurons. Journal of Neurophysiology, 2001. 86(2): p. 629–640.

20. Cummins, T., P. Sheets, and S. Waxman, The roles of sodium channels in nociception: Implications for mechanisms of pain. Mol Interv, 2007. 131(3): p. 243–257.

21. Dib-Hajj, S.D., et al., Sodium channels in normal and pathological pain. Annual Review of Neuroscience, 2010. 33: p. 325–347.

22. Cummins, T.R., et al., A novel persistent tetrodotoxin-resistant sodium current in SNS-null and wild-type small primary sensory neurons. J Neurosci, 1999. 19(24): p. RC43.

23. Barbosa, C. and T.R. Cummins, Chapter Eighteen - Unusual Voltage-Gated Sodium Currents as Targets for Pain, in Current Topics in Membranes, J.F. Robert and N. Sergei Yu, Editors. 2016, Academic Press. p. 599–638.

24. Han, C., et al., Human Na(v)1.8: enhanced persistent and ramp currents contribute to distinct firing properties of human DRG neurons. J Neurophysiol, 2015. 113(9): p. 3172–85.

25. Dib-Hajj, S.D., et al., Two tetrodotoxin-resistant sodium channels in human dorsal root ganglion neurons. FEBS Lett, 1999. 462(1-2): p. 117–20.

26. Han, C., J. Huang, and S.G. Waxman, Sodium channel Nav1.8: emerging links to human disease. Neurology, 2016. 86(5): p. 473–483.

27. Abrahamsen, B., et al., The Cell and Molecular Basis of Mechanical, Cold, and Inflammatory Pain. Science, 2008. 321(5889): p. 702-705.

28. Cummins, T.R. and S.G. Waxman, Downregulation of tetrodotoxin-resistant sodium currents and upregulation of a rapidly repriming tetrodotoxin-sensitive sodium current in small spinal sensory neurons after nerve injury. Journal of Neuroscience, 1997. 17(10): p. 3503–3514.

29. Dib-Hajj, S.D., et al., Plasticity of sodium channel expression in DRG neurons in the chronic constriction injury model of neuropathic pain. Pain, 1999. 83(3): p. 591–600.

30. Gold, M.S., et al., Hyperalgesic agents increase a tetrodotoxin-resistant Na+ current in nociceptors. Proceedings of the National Academy of Sciences, 1996. 93(3): p. 1108–1112.

31. Okuse, K., et al., Regulation of expression of the sensory neuron-specific sodium channel SNS in inflammatory and neuropathic pain. Molecular and Cellular Neuroscience, 1997. 10(3-4): p. 196–207.

32. Tanaka, M., et al., SNS Na+ channel expression increases in dorsal root ganglion neurons in the carrageenan inflammatory pain model. NeuroReport, 1998. 9(6): p. 967–972.

33. Faber, C.G., et al., Gain-of-function Nav1.8 mutations in painful neuropathy. Proceedings of the National Academy of Sciences, 2012. 109(47): p. 19444–19449.

34. Han, C., et al., The G1CC2S Nav1.8 mutation in small fibre neuropathy: impaired inactivation underlying DRG neuron hyperexcitability. Journal of Neurology, Neurosurgery, and Psychiatry, 2014. 85(5): p. 499–505.

35. Khasar, S.G., M.S. Gold, and J.D. Levine, A tetrodotoxin-resistant sodium current mediates inflammatory pain in the rat. Neurosci Lett, 1998. 256(1): p. 17–20.

36. Lai, J., et al., Inhibition of neuropathic pain by decreased expression of the tetrodotoxin-resistant sodium channel, NaV1.8. Pain, 2002. 95(1-2): p. 143–52.

37. Akopian, A.N., et al., The tetrodotoxin-resistant sodium channel SNS has a specialized function in pain pathways. Nat Neurosci, 1999. 2(6): p. 541–8.

38. Zimmermann, K., et al., Sensory neuron sodium channel Nav1.8 is essential for pain at low temperatures. Nature, 2007. 447(7146): p. 855–8.

39. Blair, N.T. and B.P. Bean, Role of Tetrodotoxin-Resistant Na+ Current Slow Inactivation in Adaptation of Action Potential Firing in Small-Diameter Dorsal Root Ganglion Neurons. The Journal of Neuroscience, 2003. 23(32): p. 10338–10350.

40. Boyer, L.V., et al., Antivenom for critically ill children with neurotoxicity from scorpion stings. N Engl J Med, 2009. 360(20): p. 2090–8.

41. Rowe, A.H., et al., Isolation and characterization of CvIV4: a pain inducing alpha-scorpion toxin. PLoS One, 2011. 6(8): p. e23520.

42. Curry, S.C., et al., Envenomation by the scorpion Centruroides sculpturatus. J Toxicol Clin Toxicol, 1983. 21(4-5): p. 417–49.

43. Simard, J.M., H. Meves, and D.D. Watt, Neurotoxins in venom from the North American scorpion, Centruroides sculpturatus Ewing, in Natural Toxins: Toxicolgy, Chemistry and Safety, R.F. Keeler, N.B. Mandava, and A.T. Tu, Editors. 1992, Alaken, Inc.: Fort Collins, CO. p. 236–263.

44. Rowe, A.H. and M.P. Rowe, Risk assessment by grasshopper mice (Onychomys spp.) feeding on neurotoxic prey (Centruroides spp.). Animal Behaviour, 2006. 71: p. 725–734.

45. Rowe, A.H. and M.P. Rowe, Physiological resistance of grasshopper mice (Onychomys spp.) to Arizona bark scorpion (Centruroides exilicauda) venom. Toxicon, 2008. 52: p. 597–605.

46. Rowe, A.H., et al., Voltage-gated sodium channel in grasshopper mice defends against bark scorpion toxin. Science, 2013. 342(6157): p. 441-6.

47. Abd El-Aziz, T.M., et al., Identification and Characterization of Novel Proteins from Arizona Bark Scorpion Venom That Inhibit Nav1.8, a Voltage-Gated Sodium Channel Regulator of Pain Signaling. Toxins (Basel), 2021. 13(7).

48. George, K., et al., Structural and Functional Characterization of a Novel Scorpion Toxin that Inhibits Na(V)1.8 via Interactions With the DI Voltage Sensor and DII Pore Module. Front Pharmacol, 2022. 13: p. 846992.

49. Catterall, W.A., et al., Voltage-gated ion channels and gating modifier toxins. Toxicon, 2007. 49(2): p. 124–141.

50. Possani, L.D., et al., Scorpion toxins specific for Na^+^-channels. European Journal of Biochemistry, 1999. 264: p. 287–300.

51. Possani, L.D., et al., Peptides and genes coding for scorpion toxins that affect ion-channels. Biochimie, 2000. 82: p. 861–868.

52. Cestèle, S., et al., Voltage sensor-trapping: enhanced activation of sodium channels by beta-scorpion toxin bound to the S3-S4 loop in domain II. Neuron, 1998. 21(4): p. 919–931.

53. Espino-Solis, G.P., et al., Isolation and molecular cloning of beta-neurotoxins from the venom of the scorpion Centruroides suffusus suffusus. Toxicon, 2011. 57(5): p. 739–746.

54. Zhang, J.Z., et al., Structure-Function Map of the Receptor Site for beta-Scorpion Toxins in Domain II of Voltage-gated Sodium Channels. Journal of Biological Chemistry, 2011. 286(38): p. 33641–33651.

55. Clairfeuille, T., et al., Structural basis of alpha-scorpion toxin action on Na-v channels. Science, 2019. 363(6433): p. 1302-+.

56. Chatterjee, S., et al., The voltage-gated sodium channel pore exhibits conformational flexibility during slow inactivation. J Gen Physiol, 2018. 150(9): p. 1333–1347.

57. Fazan, R., Jr., et al., Slow inactivation of sodium currents in the rat nodose neurons. Auton Neurosci, 2001. 87(2-3): p. 209–16.

58. Ogata, N. and H. Tatebayashi, Slow inactivation of tetrodotoxin-insensitive Na+ channels in neurons of rat dorsal root ganglia. J Membr Biol, 1992. 129(1): p. 71–80.

59. Rush, A.M., et al., Electrophysiological properties of sodium current subtypes in small cells from adult rat dorsal root ganglia. J Physiol, 1998. 511 **(Pt 3)**(Pt 3): p. 771–89.

60. Scholz, A., et al., Complex blockade of TTX-resistant Na+ currents by lidocaine and bupivacaine reduce firing frequency in DRG neurons. J Neurophysiol, 1998. 79(4): p. 1746–54.

61. Zhang, H.B. and B.P. Bean, Cannabidiol Inhibition of Murine Primary Nociceptors: Tight Binding to Slow Inactivated States of Na(v)1.8 Channels. J Neurosci, 2021. 41(30): p. 6371–6387.

62. Sheets, P.L., et al., Differential block of sensory neuronal voltage-gated sodium channels by lacosamide [(2R)-2-(acetylamino)-N-benzyl-3-methoxypropanamide], lidocaine, and carbamazepine. J Pharmacol Exp Ther, 2008. 326(1): p. 89–99.

63. Rogers, J.C., et al., Molecular determinants of high affinity binding of α-scorpion toxin and sea anemone toxin in the S3-S4 extracellular loop in domain IV of the Na^+^ channel α subunit. The Journal of Biological Chemistry, 1996. 271(July 5): p. 15950–15962.

64. Bosmans, F. and J. Tytgat, Voltage-gated sodium channel modulation by scorpion α-toxins. Toxicon, 2007. 49: p. 142–158.

65. Joel Z. Zhang, V.Y.-Y., Todd Scheuer, Izhar Karbat, Lior Cohen, Dalia Gordon, Michael Gurevitz, William A. Catterall, Mapping the Interaction Site for a B-Scorpion Toxin in the Pore Module of Domain III of Voltage-gated Na+ Channels. Journal of Biological Chemistry, 2012. 287(36): p. 30719–30728.

66. Neumann, B., S. McCarthy, and S. Gonen, Structural basis of inhibition of human Na(V)1.8 by the tarantula venom peptide Protoxin-I. Nat Commun, 2025. 16(1): p. 1459.

67. Priest, B.T., et al., ProTx-I and ProTx-II: gating modifiers of voltage-gated sodium channels. Toxicon, 2007. 49(2): p. 194–201.

68. Zhang, F., et al., Naja atra venom peptide reduces pain by selectively blocking the voltage-gated sodium channel Nav1.8. J Biol Chem, 2019. 294(18): p. 7324–7334.

69. Deuis, J.R., et al., The Tarantula Venom Peptide Eo1a Binds to the Domain II S3-S4 Extracellular Loop of Voltage-Gated Sodium Channel Na(V)1.8 to Enhance Activation. Front Pharmacol, 2021. 12: p. 789570.

70. Corona, M., et al., Genes and peptides from the scorpion Centruroides sculpturatus Ewing, that recognize Na+-channels. Toxicon, 2001. 39: p. 1893–1898.

71. Couraud, F. and E. Jover, Mechanism of Action of Scorpion Toxins, in Handbook of Natural Toxins, A.T. Tu, Editor. 1984, Marcel Dekker, Inc.: New York, N.Y. p. 659–678.

72. Ekberg, J., et al., muO-conotoxin MrVIB selectively blocks Nav1.8 sensory neuron specific sodium channels and chronic pain behavior without motor deficits. Proc Natl Acad Sci U S A, 2006. 103(45): p. 17030–5.

73. Elisa Redaelli, R.R.C., Deyanira Fuentes Silva, Herlinda Clement, Emanuele Schiavon, Fernando Z. Zamudio, George Odell, Annarosa Arcangeli, Jeffrey J. Clare, Alejandro Alagon, Ricardo C. Rodriguez de la Vega, Lourival D. Possani, Enzo Wanke, Target promiscuity and heterogeneous effects of tarantula venom peptides affecting Na+ and K+ ion channels. The Journal of Biological Chemistry, 2010. 285(6): p. 4130–4142.

74. Green, B.R. and B.M. Olivera, Chapter Three - Venom Peptides From Cone Snails: Pharmacological Probes for Voltage-Gated Sodium Channels, in Current Topics in Membranes, J.F. Robert and N. Sergei Yu, Editors. 2016, Academic Press. p. 65–86.

75. Rodriguez de la Vega, R. and L.D. Possani, Overview of scorpion toxins specific for Na+ channels and related peptides: biodiversity, structure-function relationships and evolution. Toxicon, 2005. 46: p. 831–844.

76. Bosmans, F. and K.J. Swartz, Targeting voltage sensors in sodium channels with spider toxins. Trends in Pharmacological Sciences, 2010. 31(4): p. 175–182.

77. Gilchrist, J. and F. Bosmans, Using voltage-sensor toxins and their molecular targets to investigate NaV1.8 gating. The Journal of Physiology, 2018. 596(10): p. 1863–1872.

78. Ye, P., et al., Scorpion toxin BmK I directly activates Nav1.8 in primary sensory neurons to induce neuronal hyperexcitability in rats. Protein Cell, 2015. 6(6): p. 443–52.

79. Finol-Urdaneta, R.K., et al., Multitarget nociceptor sensitization by a promiscuous peptide from the venom of the King Baboon spider. Proc Natl Acad Sci U S A, 2022. 119(5).

80. Yang, M. and M. Zhou, mu-conotoxin TsIIIA, a peptide inhibitor of human voltage-gated sodium channel hNa(v)1.8. Toxicon, 2020. 186: p. 29–34.

81. Li, Z., Q. Wu, and N. Yan, A structural atlas of druggable sites on Na(v) channels. Channels (Austin), 2024. 18(1): p. 2287832.

82. Zhang, A.H., et al., A complicated complex: Ion channels, voltage sensing, cell membranes and peptide inhibitors. Neuroscience Letters, 2018. 679: p. 35–47.

83. Mohamed Abd El-Aziz, T., Xiao, Y., Kline, J., Gridley, H., Heaston, A., Linse, K.D., Ward, M.J., Rokyta, D.R., Stockand, J.D., Cummins, T.R., Fornelli, L., and Rowe, A.H., Identification and Characterization of Novel Proteins from Arizona Bark Scorpion Venom that Inhibit Nav1.8, a Voltage-gated Sodium Channel Regulator of Pain Signaling. Toxins, 2021. 13(501).

